# Distinct human epithelial invasion and translocation pathways reveal divergent infection strategies of *Salmonella* Typhimurium and Paratyphi A

**DOI:** 10.64898/2026.12.17.774103

**Authors:** Reza R.A. Naderi, Leonhard Breitsprecher, Katrin Künnemann, Mathias Müsken, Manfred Rohde, Eva J. Wunschel, Benjamin Heidrich, Ohad Gal-Mor, Michael Hensel, Ralph Goethe, Guntram A. Grassl

**Affiliations:** Institute of Medical Microbiology and Hospital Epidemiology, Hannover Medical School, Hannover Germany; Abt. Mikrobiologie, Universität Osnabrück, Osnabrück, Germany; CellNanOs – Center of Cellular Nanoanalytics Osnabrück, Universität Osnabrück, Osnabrück, Germany; German Center for Infection Research (DZIF), Partner Site Hannover-Braunschweig, Hannover, Germany; Central Facility for Microscopy, Helmholtz Centre for Infection Research, Inhoffenstr. 7, 38124 Braunschweig, Germany; Department of Gastroenterology, Hepatology and Endocrinology, Hannover Medical School, Hannover, Germany; The Infectious Diseases Research Laboratory, Sheba Medical Center, Tel-Hashomer, Israel; Department of Clinical Microbiology and Immunology, Gray Faculty of Medical and Health Sciences, Tel-Aviv University, Tel-Aviv, Israel; Institute of Microbiology, University of Veterinary Medicine Hannover, Hannover, Germany

**Keywords:** *Salmonella* Typhimurium, *Salmonella* Paratyphi A, Serovar, epithelial translocation, epithelial barrier, organoids

## Abstract

*Salmonella* Typhimurium (STm) and *Salmonella* Paratyphi A (SPA) are closely related serovars of *Salmonella enterica* subsp. *enterica* that differ markedly in their disease manifestations. Whereas STm primarily causes gastroenteritis in humans, SPA causes systemic enteric fever. Both serovars initiate infection by crossing the intestinal epithelium, yet the cellular mechanisms underlying their distinct pathogenic outcomes remain poorly understood. Here, using human intestinal organoids and polarized epithelial organoid-derived monolayers, we demonstrate that SPA exhibits enhanced epithelial invasion and translocation compared with STm in human, but not murine, intestinal models, highlighting the importance of human-specific models for investigating enteric fever pathogenesis. Strikingly, while STm invades multiple epithelial cell types, SPA preferentially targets MUC2-positive goblet cells, exploiting these specialized epithelial cells as a route for intestinal barrier crossing. Serial block-face scanning electron microscopy further reveals distinct intracellular compartmentalization: STm translocates within individual vacuoles, whereas SPA accumulates in large intracellular compartments within goblet cells. Mechanistically, we identify fundamentally different cellular translocation pathways, with STm relying on a dynamin-dependent route, while SPA employs a clathrin- and dynamin-independent, Ras-ARF6 dependent mechanism. These distinct invasion strategies are accompanied by differential epithelial immune activation: STm induces robust IL-18 secretion, whereas SPA fails to elicit a comparable response. Together, our findings reveal a previously unrecognized goblet-cell-targeting invasion strategy employed by SPA and establish a link between serovar-specific epithelial entry mechanisms and differential inflammatory recognition. These findings identify distinct epithelial invasion strategies as a potential determinant of the divergent host responses and disease manifestations associated with STm and SPA.

**Graphical Abstract:** 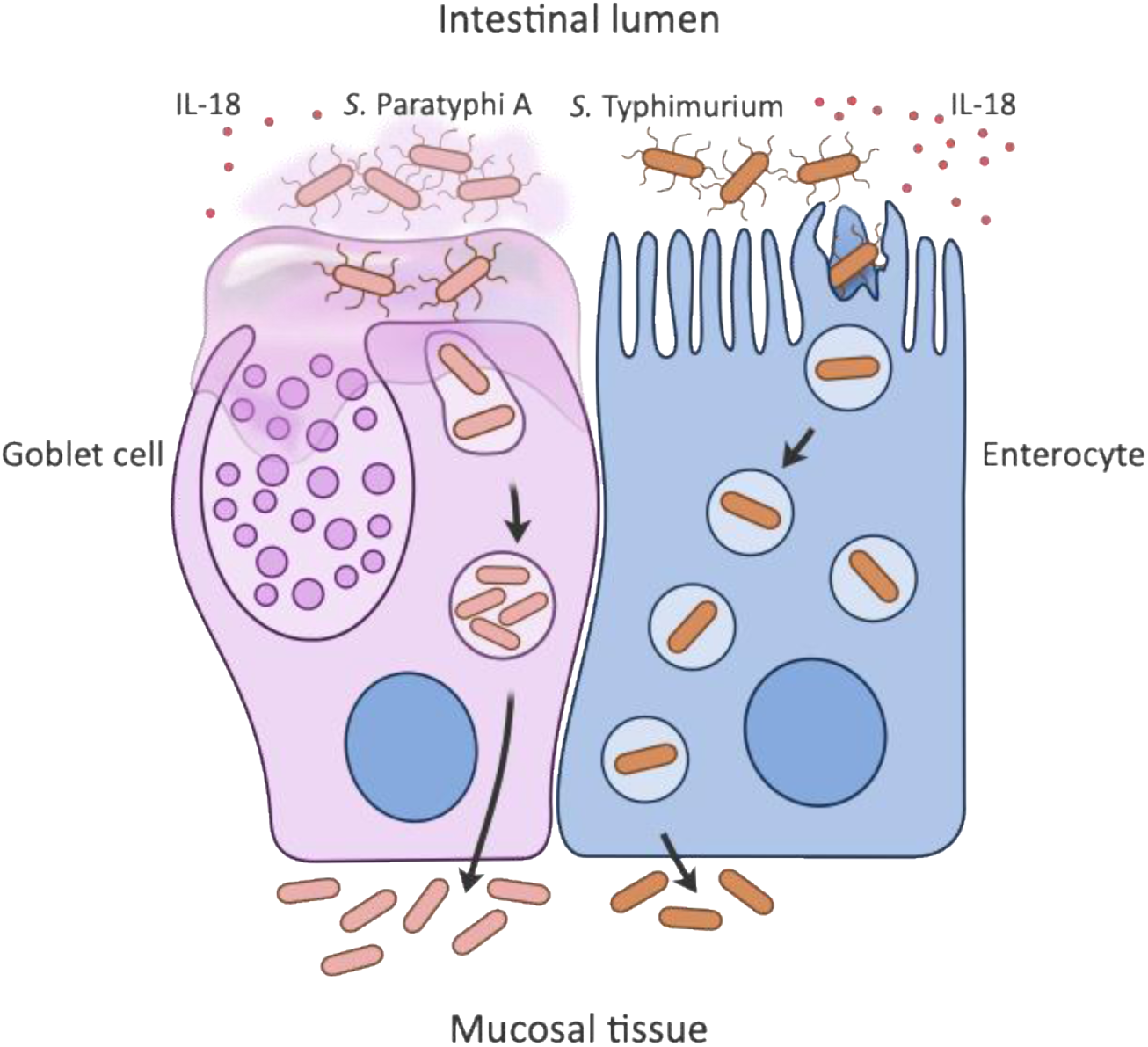

**Divergent Epithelial Invasion and Translocation Strategies of *Salmonella enterica* Serovars:** *S.* Typhimurium and *S.* Paratyphi A employ distinct epithelial invasion and translocation strategies. STm uses a broadly invasive, dynamin-dependent route triggering robust IL-18 production. Conversely, SPA adopts a stealthy, goblet cell-associated strategy via a Ras–ARF6-dependent, dynamin-independent pathway with minimal immune activation, prioritizing silent systemic dissemination.

## Introduction

*Salmonella enterica* comprises numerous serovars that cause clinically distinct diseases ranging from self-limiting gastroenteritis to life-threatening systemic enteric fever. Non-typhoidal serovars such as *S.* Typhimurium (STm) have a broad host range and are a leading cause of inflammatory diarrhea, typically producing a localized, self-limiting gastroenteritis characterized by fever, abdominal cramps, and profuse diarrhea with robust intestinal inflammation and neutrophil recruitment. In contrast, *Salmonella* Paratyphi A (SPA) is a human-restricted pathogen that causes paratyphoid fever, a systemic infectious disease clinically similar to typhoid fever caused by *Salmonella* Typhi. Together, these diseases are referred to as enteric fever which is dominated by systemic symptoms, such as sustained fever, bacteremia, headache, abdominal pain, and hepatosplenomegaly while intestinal symptoms may be mild or absent.^1,2^ Thus, despite sharing a common route of entry via oral ingestion and epithelial translocation, STm elicits a localized mucosal inflammatory response that limits infection largely to the gut, whereas SPA efficiently disseminates systemically with minimal intestinal inflammation. Given that STm and SPA share > 95 % genome identity and a conserved repertoire of virulence islands, these divergent disease outcomes likely stem from subtle regulatory or mechanistic variations.^34^

The intestinal epithelium and its overlying mucus layer form the critical interface where *Salmonella* first engages with the host. STm and SPA employ two type III secretion systems (T3SS). One encoded on *Salmonella* Pathogenicity Island 1 (SPI-1) for injecting effectors that remodel the actin cytoskeleton to induce membrane ruffling, and to promote bacterial uptake into non-phagocytic cells (T3SS-1).^5,6^ Following host cell entry, a second T3SS encoded on *Salmonella* Pathogenicity Island 2 (SPI-2) is induced. The SPI-2 encoded T3SS (T3SS-2) translocates a distinct set of effectors into the host cytosol, preventing phagolysosomal fusion, and creating a permissive intracellular niche that supports bacterial replication within the *Salmonella*-containing vacuole (SCV).^5,7^

In contrast to the wealth of data on epithelial invasion, much less is known about how STm and SPA traverse the intestinal epithelium during the early stages of infection. Recent transcriptomic analyses have shown that intracellular SPA and STm differ markedly in the expression of SPI-1, motility, chemotaxis and carbon utilization pathways, suggesting that their intracellular programs and reinvasion capacities are distinct.^8^

Therefore, we performed a direct comparison of STm and SPA to define the mechanisms by which these serovars invade and translocate across the human intestinal epithelium. We used primary human intestinal epithelial monolayers and colonoids, combined with SPI-1, SPI-2 and flagellin-deficient mutants, quantitative translocation and invasion assays, high-resolution fluorescence and electron microscopy, and targeted pharmacological inhibition of host endocytic pathways. We demonstrate that SPA and STm use mechanistically distinct, host-mediated translocation pathways to cross the intestinal epithelium.

## Results

### SPA exhibits enhanced invasion and translocation across human, but not murine, intestinal epithelial monolayers

To investigate STm and SPA translocation across the human intestinal epithelium, we established a 2D intestinal colonoid-derived monolayer system cultured on Transwell inserts. STm 14028 rapidly translocated across the epithelium within 30 min post-infection (p.i.), with comparable basal CFU counts at 2 and 4 h p.i., whereas no translocation was observed for *E. coli* (Supplementary Figure S1A, C). Unaltered TEER and Lucifer Yellow permeability at 30 min p.i. indicated preserved epithelial barrier integrity, supporting a transcellular route of STm translocation (Supplementary Figure S1B, D, E). However, TEER decreased significantly at 4 h p.i. with STm, indicating subsequent epithelial barrier disruption (Supplementary Figure S1B). Therefore, to investigate transcellular pathways through an intact epithelial barrier rather than paracellular leakage, we performed the following translocation experiments at 30 min post infection.

To compare the epithelial invasion and translocation capacities of STm and SPA, we infected murine and human intestinal epithelial monolayers and quantified invasion and basolateral translocation. In murine epithelial monolayers, no significant differences were observed between STm and SPA in either invasion or translocation efficiency. Quantification of intracellular bacteria revealed comparable invasion levels for both serovars (Figure 1A). Similarly, measurement of bacteria recovered from the basal compartment showed no significant differences between STm and SPA (Figure 1B). In contrast, marked differences were observed in human intestinal epithelial monolayers. SPA exhibited significantly higher invasion efficiency compared to STm (Figure 1C). Consistently, SPA translocation across the epithelial barrier was significantly increased relative to STm (Figure 1D). Together, these results demonstrate that STm and SPA exhibit host species-specific differences in epithelial barrier crossing.

**Figure 1:**
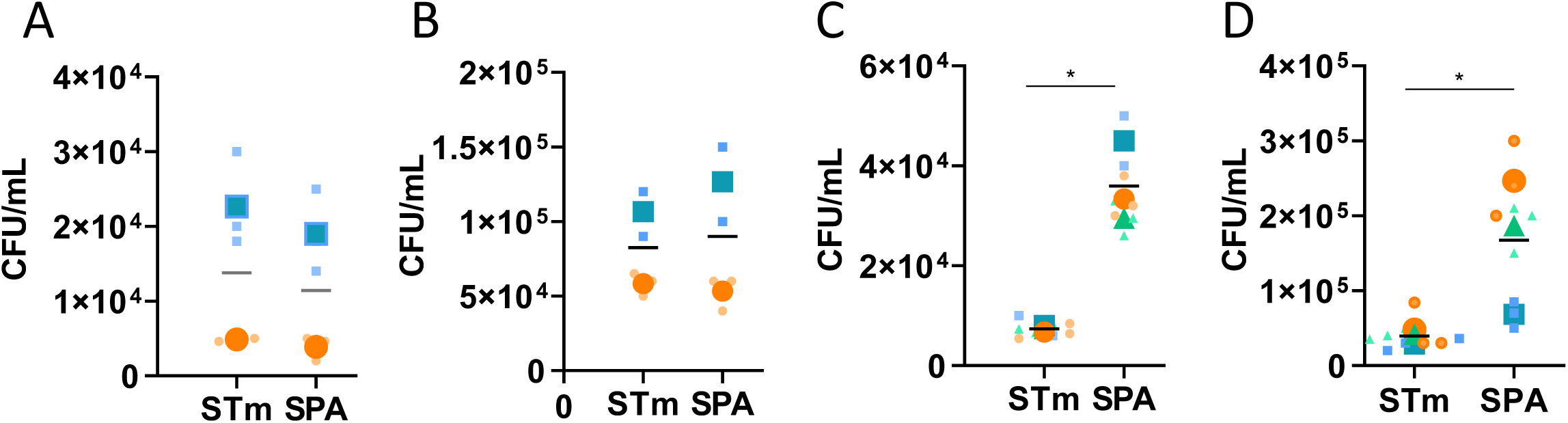
***S.* Paratyphi A translocates and invades human intestinal epithelial monolayers more efficiently than *S.* Typhimurium.** Murine and human primary intestinal epithelial monolayers were grown, differentiated, and infected with 2 × 10⁷ CFU of STm or SPA. (A) Bacterial invasion of murine intestinal epithelial monolayers. (B) Bacterial translocation across murine intestinal epithelial monolayers. (C) Bacterial invasion of human intestinal epithelial monolayers. (D) Bacterial translocation across human intestinal epithelial monolayers. Invasion was assessed using a gentamicin protection assay, and translocation was quantified by colony-forming units (CFU) recovered from the basolateral compartment. Data are presented as SuperPlots from two (A–B) or three (C–D) independent experiments. Orange circles, blue squares, and green triangles represent the first, second, and third independent experiments, respectively. Small, lightly colored symbols represent individual technical replicates, whereas larger, darker symbols represent the mean of the corresponding independent experiment. Horizontal black lines indicate the overall mean of the independent experiment means. Statistical significance was determined using a ratio paired Student’s t-test on the means of independent experiments. *p < 0.05.

To assess whether epithelial translocation requires active, temperature-dependent processes, infections were performed at 4 °C. At this temperature, host cell metabolic activity is inhibited, thereby preventing energy-dependent active transport and halting the cytoskeletal rearrangements required for internalization. Under these conditions, basal recovery of both STm and SPA was completely abolished (Supplementary Fig. S2A–B). These data demonstrate that *Salmonella* translocation across human intestinal epithelial monolayers is dependent on active host cell processes requiring physiological temperature rather than passive paracellular leakage.

### *S.* Typhimurium and *S.* Paratyphi A exhibit distinct binding patterns to mucus and epithelial surfaces

To investigate the spatial localization of STm and SPA during early infection, human intestinal epithelial monolayers were apically infected for 30 min and analyzed by scanning electron microscopy (SEM) (Figure 2). Infection with non-invasive *E. coli* resulted in low numbers of surface-associated bacteria without evidence of membrane ruffling or epithelial penetration (Figure 2BC). In contrast, upon STm infection, clear membrane remodeling in the form of ruffle-formation on the apical epithelial surface was observed (Figure 2DF, arrows). Higher magnification revealed STm was also found within mucus (Figure 2E). In contrast to STm, SPA displayed a markedly different binding pattern: SPA (arrowheads) was predominantly localized within dense mucus regions (asterisks) and was very rarely observed directly attached to brush border-containing cells (Figure 2G-I). Quantification of these bacteria-containing ruffles showed that they were frequently found in STm-infected monolayers but not observed in SPA-infected monolayers (Figure 2J).

**Figure 2.**
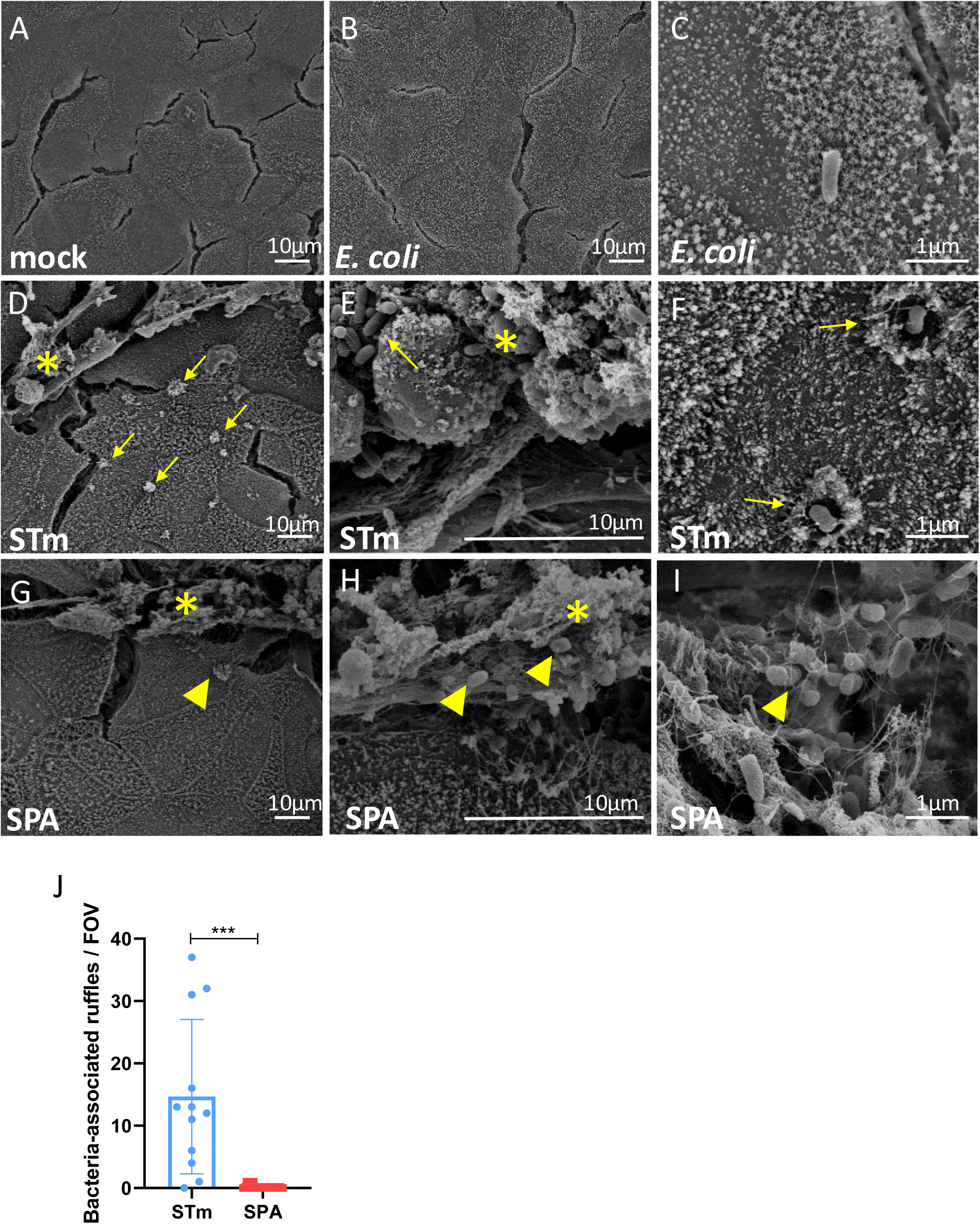
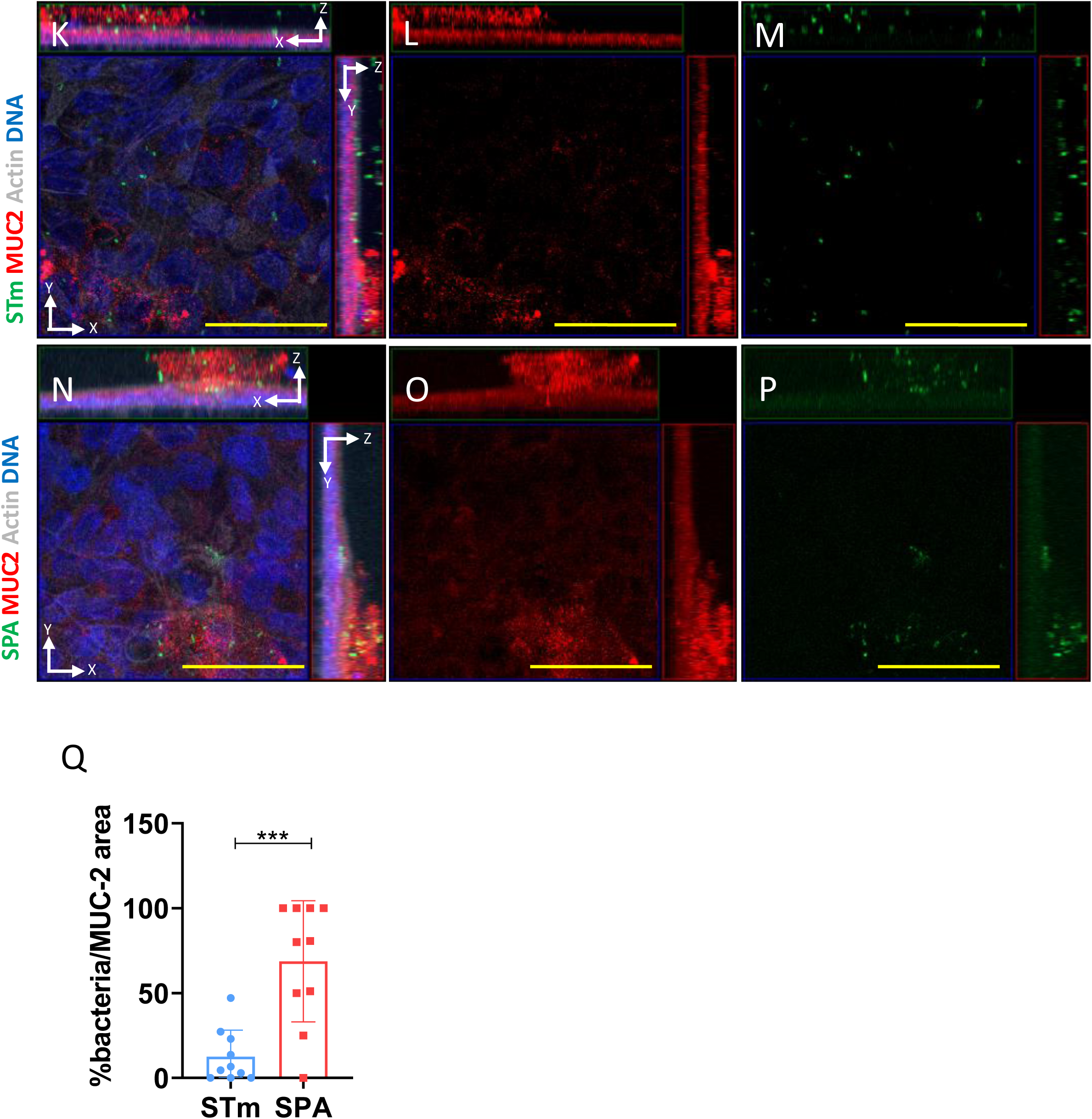
*S.* Typhimurium and *S.* Paratyphi A display distinct spatial associations with intestinal mucus and epithelial surfaces. Human primary intestinal epithelial monolayers were infected with STm, SPA, or non-invasive *E. coli* and analyzed 30 min post-infection by scanning electron microscopy (SEM) and confocal fluorescence microscopy. **(A)** Representative SEM image of an uninfected monolayer showing the epithelial surface architecture (a: artifacts in the cell layer due to shrinkage during dehydration and critical point drying). **(B, C)** *E. coli*-infected monolayers showing individual bacteria associated with the epithelial surface without prominent membrane remodeling. **(D–F)** STm-infected monolayers. STm (arrows) was broadly distributed across the epithelial surface, with bacteria detected in both exposed epithelial regions and mucus-containing areas. Membrane ruffling and local epithelial surface remodeling were observed at sites of bacterial interaction (yellow arrows in D). **(G–I)** SPA-infected monolayers. In contrast to STm, SPA (arrowheads) was preferentially detected within mucus-rich regions and frequently appeared embedded within dense mucus-associated structures (asterisks), whereas relatively few bacteria were observed directly on exposed epithelial surfaces. **(J)** Quantification of bacteria associated with ruffle formation. Bars represent mean ± SEM. Student’s t-test, \*\*\**p* < 0.001. **(K–P)** Confocal fluorescence microscopy and orthogonal views of STm- and SPA-infected monolayers. STm showed a dispersed distribution across both MUC2-positive and MUC2-negative epithelial regions **(K–M)**, whereas SPA showed a more localized distribution with pronounced accumulation in MUC2-positive mucus-rich regions **(N–P)**. Merged images (**K, N)**, MUC2 (**L, O)**, and the bacteria (**M, P)**. Bacteria are shown in green, MUC2 in red, actin (phalloidin) in gray, and nuclei (DAPI) in blue; scale bar: 10 µm. **(Q)** Quantification of bacterial association with MUC2-positive regions at 30 min post-infection demonstrated significantly greater mucus association of SPA compared with STm. Bars represent mean ± SEM. Student’s t-test, \*\*\**p* < 0.001.

To further validate these observations, infected monolayers were stained for nuclei (DAPI), mucin-2 (MUC2), and bacteria, and analyzed by confocal microscopy. STm was found associated with both MUC2-positive (goblet cells) and MUC2-negative epithelial cells (Figure 2K-M), confirming a broad unspecific epithelial interaction. In contrast, SPA was almost exclusively associated with MUC2-positive cells and was rarely detected on MUC2-negative epithelial cells (Figure 2N-P). A quantitative count of bacteria binding to MUC-2+ cells confirmed this impression (Figure 2Q). Together, these results demonstrate that SPA has a distinct tropism towards goblet cells while STm interacts broadly with various epithelial cell types.

### Serial block-face electron microscopy reveals distinct spatial organization of STm and SPA at the intestinal epithelium

To elucidate the spatial dynamics of STm and SPA interactions with the human intestinal epithelium at ultrastructural resolution, infected epithelial monolayers were analyzed using serial block-face scanning electron microscopy (SBF-SEM). Serial sectioning enabled detailed three-dimensional reconstruction, allowing precise visualization of individual bacterial localization and distribution within the epithelial layer. SBF-SEM revealed strikingly distinct spatial organization patterns between the two serovars (Figure 3). Uninfected monolayers showed an intact brush border and fully polarized cells, with cell protrusions migrating into the pores of the permeable support (Figure 3A-C). In STm-infected monolayers, bacteria were predominantly observed as single bacteria inside actin ruffles during the invasion process and as single entities internalized into epithelial cells, each enclosed within a membrane-bound compartment containing a solitary bacterium (Figure 3D-F). In contrast, SPA exhibited a highly localized and clustered distribution within the mucus layer overlying goblet cells and frequently accumulating in dense aggregates at more electron-dense and mucus-containing goblet cells (Figure 3G). Three-dimensional reconstructions revealed that multiple SPA bacteria were enclosed within a single large membrane-bound compartment inside these goblet cells, adjacent to mucus (Figure 3H, I), a configuration we did not observe in STm-infected cells. Three-dimensional fly-through reconstructions of cells infected with STm or SPA are provided in Supplementary Videos 1 and 2. This suggests a potential for cooperative or coordinated entry and translocation mechanisms in SPA which has been shown before for entry into HeLa cells^9^. These ultrastructural findings are consistent with complementary fluorescence microscopy and conventional SEM data, which demonstrated widespread surface association of STm across the epithelial monolayer, while SPA preferentially localized to MUC2-positive mucus domains. Together, these multimodal imaging approaches reveal fundamentally different host-pathogen interaction strategies: STm engages in a broadly distributed, individualistic invasion, whereas SPA exhibits a clustered, mucus-tropic colonization pattern, highlighting serovar-specific adaptations to the intestinal epithelial niche.

**Figure 3:**
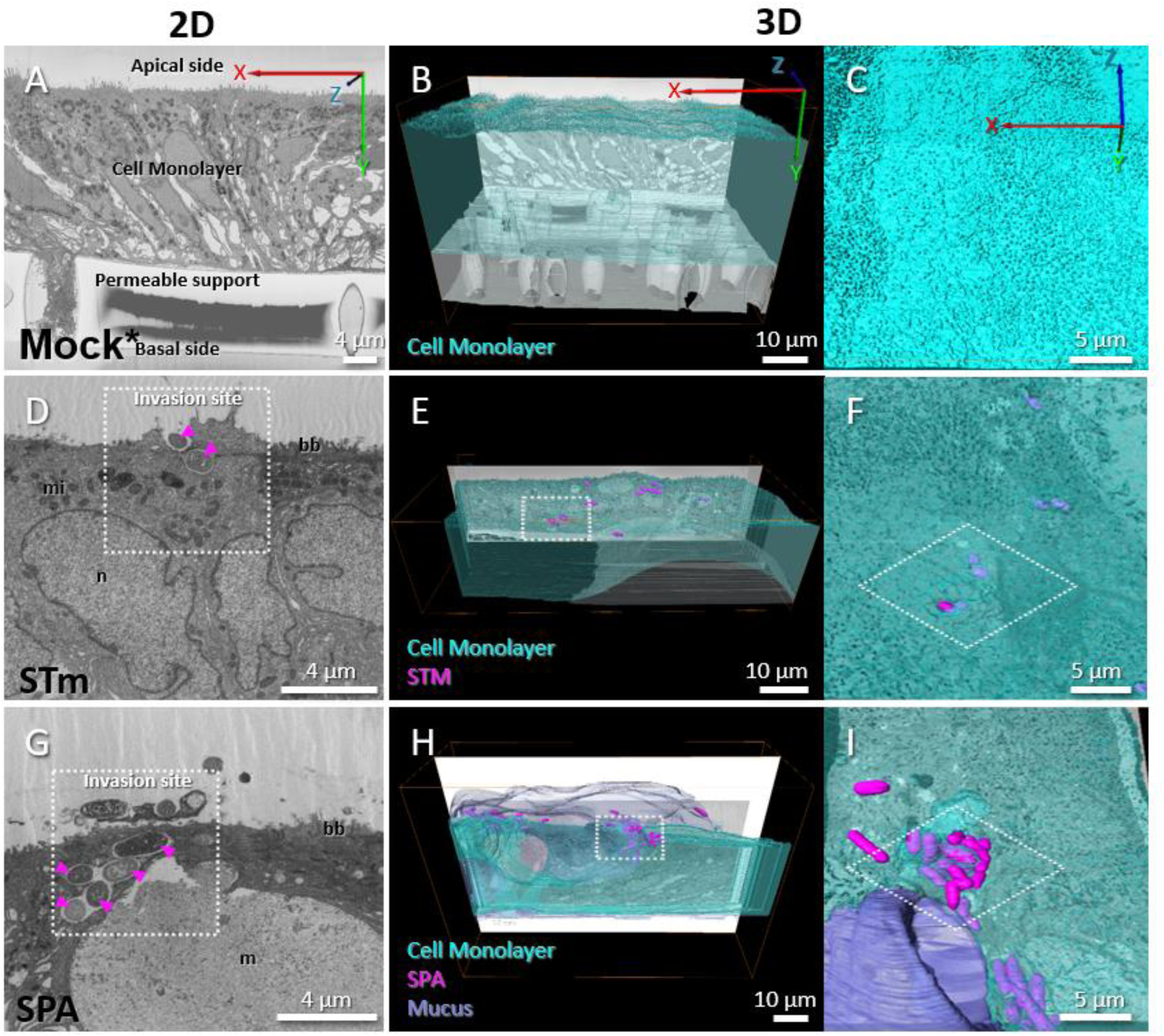
STm and SPA are enclosed in distinct compartments during translocation across the human intestinal epithelium. Human primary epithelial cells were seeded on Transwell filter inserts and cultivated for 13 days before infection with 2×10⁷ STm or SPA for 30 min, then processed for ultrastructural and volumetric investigation via SBF-SEM. **(A)** Representative cross-section from an SBF-SEM stack of an uninfected area, showing an intact brush border and polarized cells, as well as the permeable support membrane, including pores with migrating cell protrusions. **(B, C)** Volumetric reconstruction of the same uninfected area, viewed en face and focused on the apical side. **(D)** STm invasion site showing membrane ruffling and invading bacteria (magenta arrowheads). **(E, F)** Volumetric reconstruction of STm-infected cells showing local surface remodeling and a dispersed distribution of bacteria across different infected cells. **(G)** SPA invasion site showing multiple intracellular bacteria (magenta arrowheads) enclosed within a single large membrane-bound compartment inside a goblet cell adjacent to a mucus-rich region. **(H, I)** Volumetric reconstruction of the same area, showing large invasion sites adjacent to a mucus-rich region within a more electron dense, mucus-containing goblet cell. White dotted outlines indicate the same area shown in both the 2D and 3D visualizations. Abbreviations: bb, brush border; mi, mitochondria; m, mucus; n, nucleus. Cyan, cell monolayer; magenta, bacteria; dark blue, mucus.

### SPI-1- and SPI-2-encoded type III secretion systems as well as flagella contribute to translocation of *S.* Typhimurium and *S*. Paratyphi A across the epithelium

While T3SS-1 translocated effectors are crucial for invasion into non-phagocytic cells, T3SS-2 translocated effectors are known to be important for intracellular survival.^7^ To assess the role of SPI-1- and SPI-2-encoded T3SS in human intestinal epithelial invasion and transcytosis, monolayers were infected with wild-type STm, SPA, or mutant strains lacking functional SPI-1- (STm Δ*invC*, SPA Δ*invA*) or SPI-2-encoded T3SS (STm Δ*ssaV*, SPA Δ*ssaR*). As expected, invasion assays revealed that disruption of SPI-1 significantly reduced epithelial invasion in both STm and SPA, whereas STm Δ*ssaV* showed reduced invasion compared to wild-type STm and SPA Δ*ssaR* showed no significant difference in invasion compared with wild-type SPA (Figure 4A–B). These results confirm the key requirement of a functional SPI-1 T3SS for efficient bacterial invasion into epithelial cells. Next, we monitored translocation to the basal compartment at 30 min post-infection. In both STm and SPA, the mutants of either SPI-1 or SPI-2 effector translocation were recovered in significantly lower numbers from the basal compartment compared to the respective wild-type strains (Figure 4CD), indicating that both secretion systems contribute to efficient epithelial translocation.

**Figure 4:**
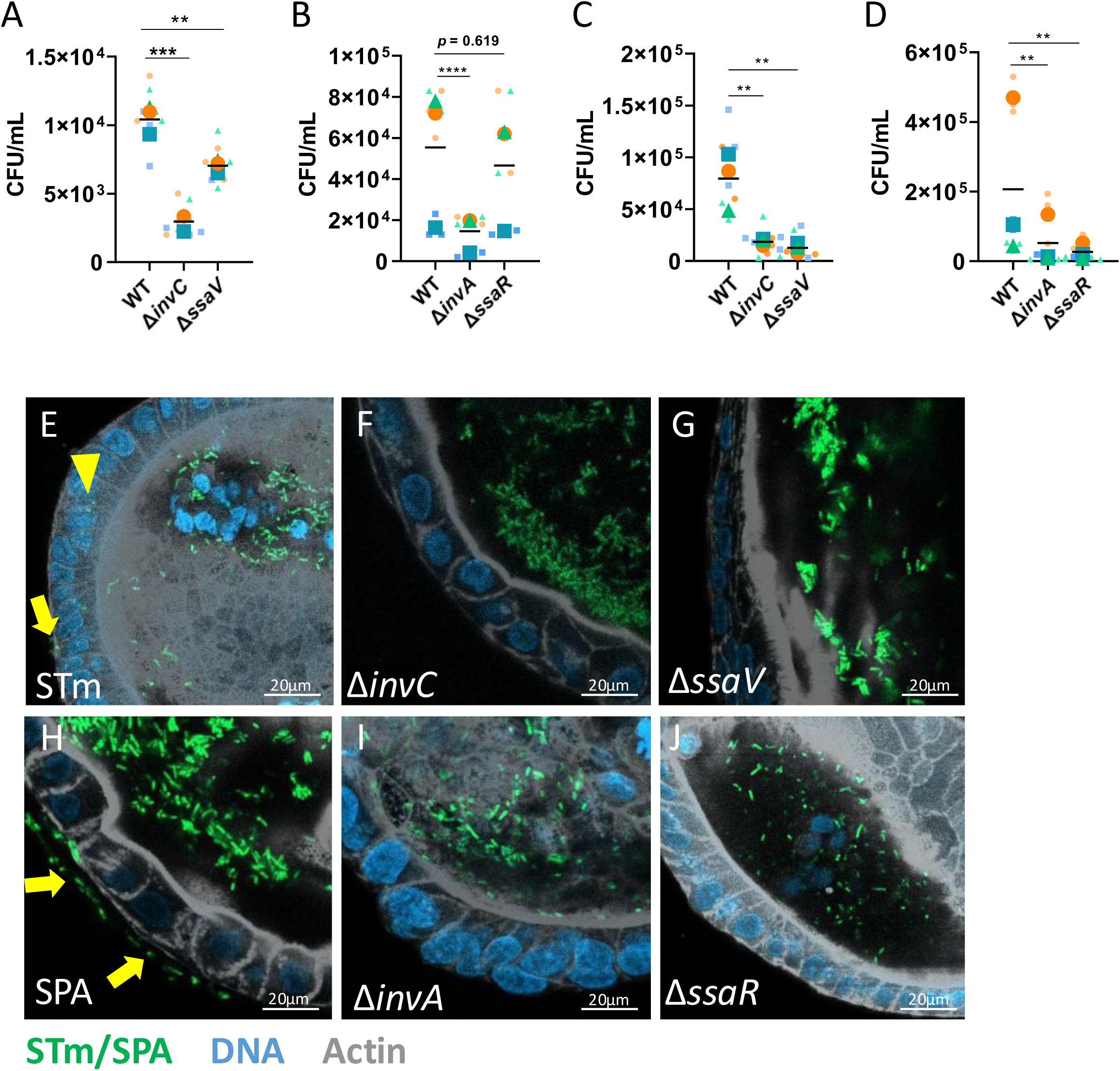
SPI-1 and SPI-2 contribute to translocation and invasion of *S.* Typhimurium and *S.* Paratyphi A in human intestinal epithelial monolayers. Human primary intestinal epithelial cells were seeded on Transwell filter inserts and cultivated for 13 days before infection with 2 × 10⁷ CFU of STm or SPA wild-type (WT) strains or their isogenic SPI-1 (Δ*invC*/Δ*invA*) and SPI-2 (Δ*ssaV*/Δ*ssaR*) T3SS mutants. **(A–B)** Invasion of STm **(A)** and SPA **(B)** WT and mutant strains was determined using a gentamicin protection assay. **(C–D**) Translocation of STm **(C**) and SPA **(D)** WT and mutant strains was quantified by plating serial dilutions of the basolateral medium 30 min post-infection. Data are presented as SuperPlots from three independent experiments. Orange circles, blue squares, and green triangles represent the first, second, and third independent experiments, respectively. Small, lightly colored symbols represent individual technical replicates, whereas larger, darker symbols represent the mean of the corresponding independent experiment. Horizontal black lines indicate the overall mean of the independent experiment means. Statistical analyses were performed on log₁₀-transformed means of independent experiments using one-way repeated-measures ANOVA followed by Dunnett’s multiple comparisons test, comparing each mutant with its corresponding WT strain. **p < 0.01, ***p < 0.001, and ****p < 0.0001. **(E–J)** Human colonoids were microinjected with WT or mutant STm and SPA strains and analyzed by confocal microscopy. WT STm **(E)** and SPA **(H)** bacteria were observed traversing the epithelial layer toward the basal side. In contrast, SPI-1 T3SS mutants (**F**, Δ*invC*; **I**, Δ*invA*) and SPI-2 T3SS mutants (**G**, Δ*ssaV*; **J**, Δ*ssaR*) exhibited impaired epithelial crossing and remained largely confined to the lumen or apical regions of the organoids. SPI-2 T3SS mutant bacteria were occasionally observed within epithelial cells but showed limited translocation across the epithelial barrier. Fluorescence labeling: bacteria (green), nuclei (DAPI, blue), and actin (phalloidin, gray). Yellow arrows and arrowheads indicate representative bacteria. Scale bars: 20 µm.

Furthermore, to further evaluate the role of SPI-1 and SPI-2 in bacterial translocation, we performed microinjection of wild-type (WT) and STm and SPA mutant strains into the lumen of human colonoids. Four hours post-injection, whole-mount confocal microscopy revealed efficient translocation of both WT STm and SPA across the epithelial barrier, with bacteria observed on the basal (outer) side of the colonoids (Figure 4EH). In contrast, mutants lacking SPI-1 (Δ*invC* or Δ*invA*) or SPI-2 (Δ*ssaV* or Δ*ssaR*) were only found in the organoid lumen or at the apical epithelial surface and failed to translocate (Figure 4FGIJ). These results demonstrate that both SPI-1 and SPI-2 encoded T3SS are required for efficient translocation of both serovars across the epithelium.

Next, we determined the contribution of bacterial flagella to epithelial barrier crossing. Differentiated primary epithelial monolayers were infected with wild-type STm or SPA, or with isogenic flagellin-deficient mutants (STm Δ*fliC*/*fljB*; SPA Δ*fliC*). Gentamicin protection assays revealed a trend towards reduced intracellular CFU counts for both STm and SPA lacking flagella compared with wild-type bacteria (Supplementary Figure S3A). In addition, deletion of flagellar components resulted in reduction in epithelial translocation for both serovars. (Supplementary Figure S3B). These data indicate that flagella are essential for efficient traversal of the epithelial barrier by both *Salmonella* serovars.

### Rapid intracellular trafficking enables efficient translocation of *Salmonella* across the human intestinal epithelium

To investigate the intracellular dynamics of *Salmonella* during epithelial translocation, we employed confocal microscopy to track the spatial distribution of STm and SPA in infected human intestinal epithelial monolayers. Monolayers were infected for 30 min, followed by a 30-minute gentamicin treatment to eliminate extracellular bacteria. Under these conditions, intracellular bacteria were predominantly localized at the apical membrane and in the upper cytoplasmic regions of epithelial cells, consistent with early entry events (Figure S4ABEF). Notably, quantitative translocation assays (Figure 1) revealed that a substantial proportion of bacteria had already crossed the epithelial barrier and were recovered in the basal compartment, indicating that transcytosis was already underway. This raised a critical question: why were no bacteria detected by immunofluorescence analyses in the basal half of the cells, despite successful translocation? To address this, we washed and fixed monolayers immediately after the 30-minute infection period without prior gentamicin treatment. In this condition, both STm and SPA were readily detected throughout the entire vertical axis of the epithelial cells, spanning from the apical to the basal cytoplasm (Figure S4CDGH). This striking difference in localization underscores the dynamic nature of intracellular trafficking: shortly after internalization, bacteria rapidly redistribute across the cell, likely via active transport mechanisms. These findings demonstrate that *Salmonella* serovars exploit rapid, active intracellular trafficking to efficiently traverse the epithelial barrier.

### *S.* Typhimurium relies on dynamin-dependent pathways for transcytosis

Our experiments indicate that STm and SPA use different invasion pathways that result in different translocation rates. Therefore, we next wanted to determine which host cell pathways are required for bacterial translocation. Since it was shown that colchicine which disrupts microtubule polymerization inhibits translocation of *L. monocytogenes*^10^, we pretreated monolayers with 10 μM colchicine for 2 hours prior to infection. Colchicine treatment did not significantly alter invasion or translocation efficiency for either STm or SPA, suggesting that microtubule-dependent trafficking does not play a role in early *Salmonella* translocation across the intestinal epithelium under our experimental conditions (Figure 5A-D). Hence, *Salmonella* utilizes different cellular routes compared to *L. monocytogenes* for crossing the epithelial barrier, bypassing classical microtubule-dependent vesicle transport mechanisms.

**Figure 5.**
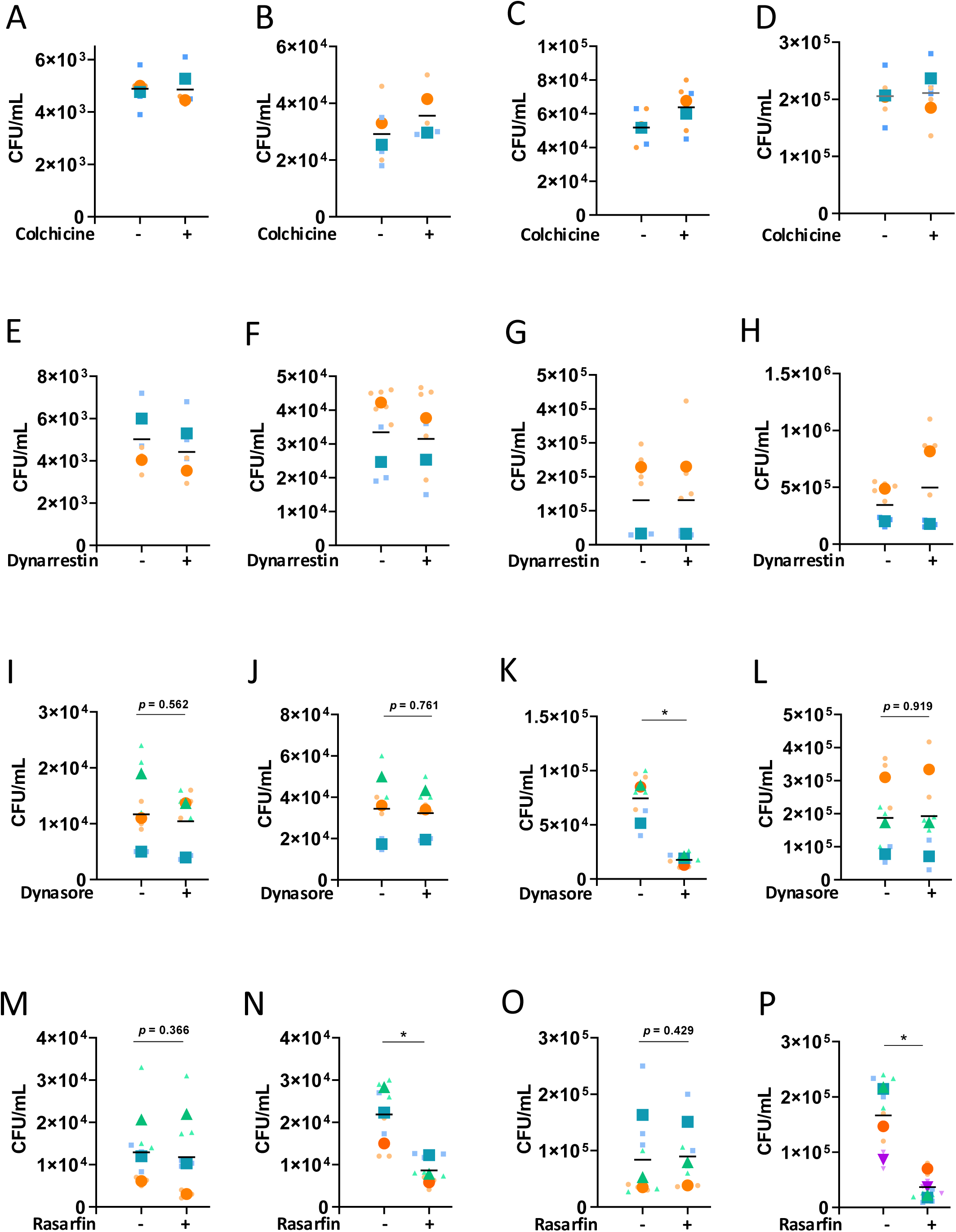
*Salmonella* Typhimurium and *Salmonella* Paratyphi A exhibit distinct epithelial translocation pathways. Differentiated human primary intestinal epithelial monolayers were pretreated with pharmacological inhibitors targeting different cellular uptake and trafficking pathways prior to apical infection with STm or SPA. Bacterial invasion and translocation were quantified by enumerating colony-forming units (CFU) recovered from the intracellular and basolateral compartments, respectively. (A–D) Effects of colchicine treatment on STm (A) and SPA (B) invasion and STm (C) and SPA (D) translocation. (E–H) Effects of dynarrestin treatment on STm (E) and SPA (F) invasion and STm (G) and SPA (H) translocation. Neither colchicine nor dynarrestin significantly affected invasion or translocation of either serovar. (I–L) Effects of dynasore (80 µM, 2 h pretreatment) on STm (I) and SPA (J) invasion and STm (K) and SPA (L) translocation. Dynasore did not significantly affect invasion of either serovar but significantly reduced STm translocation, whereas SPA translocation remained unaffected. (M–P) Effects of Rasarfin (50 µM, 2 h pretreatment) on STm (M) and SPA (N) invasion and STm (O) and SPA (P) translocation. Rasarfin significantly reduced SPA invasion and translocation, whereas STm invasion and translocation were not significantly affected. Data are presented as SuperPlots independent experiments (N=2-4). Orange circles, blue squares, green upward-pointing triangles, and purple downward-pointing triangles represent the first, second, third, and fourth independent experiments, respectively. Small, lightly colored symbols represent individual technical replicates, whereas larger, darker symbols represent the mean of the corresponding independent experiment. Horizontal black lines indicate the overall mean of the independent experiment means. Statistical significance was determined using a ratio paired Student’s t-test on the means of independent experiments. *p < 0.05.

To assess whether other endocytic or trafficking pathways contribute to epithelial translocation, we evaluated the effects of pharmacological inhibitors targeting motor protein–dependent transport, dynamin-dependent endocytosis, and Ras-ARF6-mediated endocytosis. First, epithelial monolayers were pretreated with dynarrestin, a selective inhibitor of the dynein–dynactin motor complex^11^, prior to apical infection with either STm or SPA. Dynarrestin treatment did not significantly alter the invasion or translocation efficiency of either serovar, as determined by quantification of colony-forming units (CFUs) recovered from the basal compartment, compared with untreated controls (Figure 5E-H). These findings suggest that dynein-mediated retrograde trafficking does not play a dominant role in early epithelial barrier traversal by STm or SPA under the conditions tested.

We next tested whether translocation of STm and SPA depends on dynamin-mediated endocytosis. Human intestinal epithelial monolayers were pre-treated with 80 μM dynasore, a small-molecule inhibitor of dynamin GTPase activity^31^, for two hours prior to infection. Invasion of STm or SPA was not significantly affected by dynasore treatment (Figure 5IJ), indicating that inhibition of dynamin has no major effect on *Salmonella* entry. However, inhibition of dynamin significantly impaired STm transcytosis (Figure 5K). In contrast, SPA transcytosis remained unaffected by dynasore treatment (Figure 5L), indicating that SPA utilizes a dynamin-independent mechanism to translocate across the epithelial barrier. These data support the notion that STm and SPA employ mechanistically distinct routes for translocation across the epithelium.

To dissect the different endocytic pathways of SPA and STm translocation we used rasarfin, a small-molecule inhibitor of Ras and ARF6 GTPases that blocks clathrin-independent, dynamin-independent G protein-coupled receptors-endocytosis^12^. Monolayers were pre-treated with 50 μM rasarfin for two hours prior to infection. Rasarfin-treatment did not affect STm invasion but resulted in reduced invasion of SPA (Figure 5MN). Similarly, translocation assays revealed that rasarfin had no effect on the STm translocation rates, but significantly inhibited SPA translocation to the basal compartment (Figure 5OP), indicating that SPA relies on a Ras–ARF6–dependent trafficking route that is dispensable for STm. These results demonstrate that SPA utilizes a clathrin-independent, dynamin-independent transcytosis pathway involving Ras and ARF6, in contrast to the dynamin–driven mechanism employed by STm.

### Distinct Epithelial Tropism Drives Differential Inflammatory Responses

To determine whether the distinct epithelial interactions of STm and SPA drive differential inflammatory outcomes, we infected organoid-derived monolayers for 24 h and quantified the inflammasome-associated cytokines IL-18 and IL-1β. IL-18 was selected as the primary readout due to its specificity for inflammasome activation in human intestinal epithelial cells. Previous studies indicate that STm triggers caspase-4-dependent IL-18 processing and release in these cells, whereas IL-1β is negligible and IL-8 production occurs independently of inflammasome activation^13,14^. STm infection induced robust IL-18 production, whereas SPA infection resulted in significantly lower levels (Figure 6A). In contrast, IL-1β remained below the detection limit in uninfected, STm-infected, and SPA-infected monolayers (Figure 6B). This disparity mirrors the observed invasion patterns: STm broadly invades various epithelial cells, triggering a potent inflammatory cascade, while SPA restricts invasion primarily to goblet cells. This restricted tropism suggests a “stealth” strategy that minimizes epithelial disruption, consistent with the low-inflammatory intestinal phenotype of paratyphoid infections. Together, these data indicate that the divergent epithelial tropism of STm and SPA is a key determinant of the host inflammatory response.

**Figure 6.**
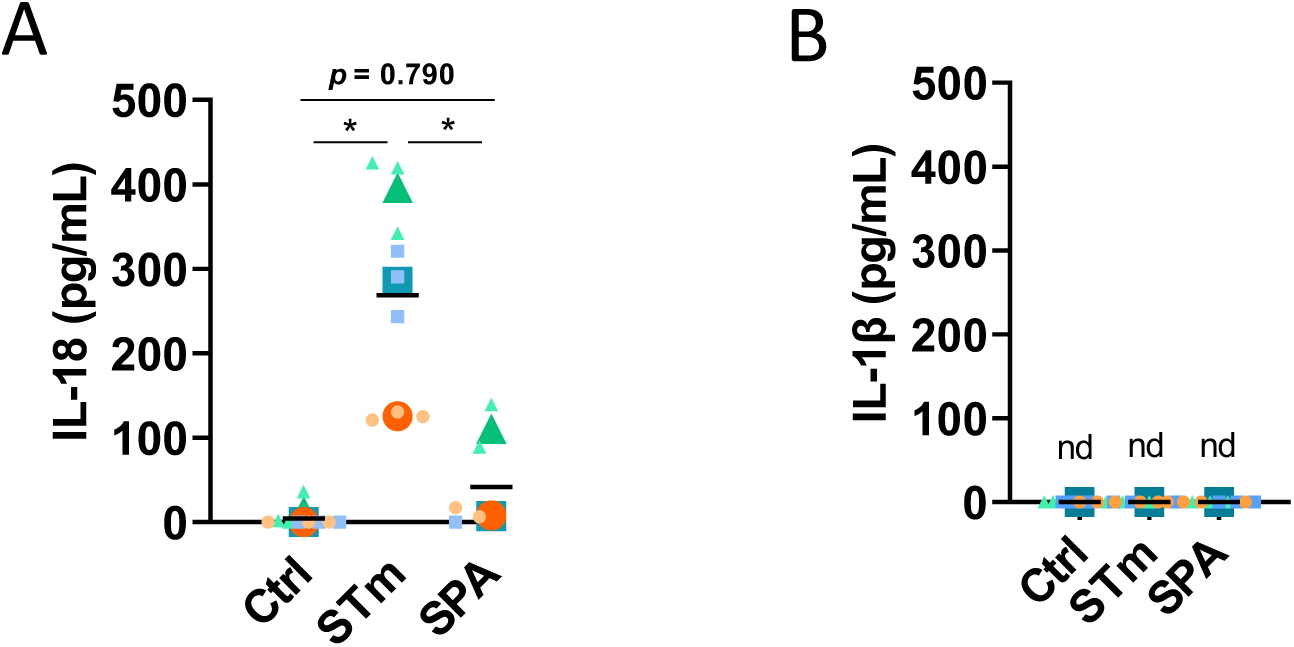
**STm, but not SPA, induces IL-18 secretion from human intestinal epithelial monolayers**. Differentiated human intestinal epithelial monolayers were infected with STm or SPA, and uninfected monolayers served as controls (Ctrl). Apical culture supernatants were collected 24 h post-infection, and cytokine concentrations were quantified by enzyme-linked immunosorbent assay (ELISA). (A) STm infection induced significantly higher IL-18 secretion compared with both uninfected controls and SPA-infected monolayers, whereas IL-18 levels in SPA-infected monolayers did not differ significantly from those in uninfected controls. (B) IL-1β concentrations were below the detection limit in uninfected, STm-infected, and SPA-infected monolayers. Data are presented as SuperPlots from (N=3) independent experiments. Orange circles, blue squares, and green upward-pointing triangles represent the first, second, and third independent experiments, respectively. Small, lightly colored symbols represent individual technical replicates, whereas larger, darker symbols represent the mean of the corresponding independent experiment. Horizontal black lines indicate the overall mean of the independent experiment means. Statistical significance in (A) was determined using one-way repeated-measures ANOVA followed by Tukey’s multiple comparisons test on the means of independent experiments. *p < 0.05. Exact p-values are indicated for non-significant comparisons.

## Discussion

In this study, we compared the ability of STm and SPA to invade and translocate across the human intestinal epithelium and investigated the underlying host and bacterial determinants that contribute to their distinct barrier-crossing strategies. Although STm and SPA share extensive genomic similarity, our data reveal that they employ mechanistically distinct strategies to cross the epithelial barrier. STm uses a dynamin-dependent translocation route that follows broad epithelial attachment associated with a strong IL-18 response. In contrast, SPA crosses the human epithelial barrier more efficiently through a mucus-associated, Ras–ARF6-dependent, dynamin-independent pathway that is associated with limited epithelial inflammatory activation. These findings provide a mechanistic framework for understanding how closely related serovars achieve different infection outcomes, including the association of SPA with systemic enteric fever and relatively limited intestinal inflammation.

### Distinct epithelial translocation strategies of STm and SPA

Using organoid-derived human intestinal epithelial monolayers, we found that SPA translocated and invaded more efficiently than STm at early time points, whereas no such difference was observed in murine intestinal epithelial monolayers. This species-specific difference suggests that human epithelial cells provide a particularly permissive environment for SPA barrier crossing that is distinct from the murine system. Early translocation occurred before significant loss of transepithelial electrical resistance or increased paracellular dye flux, supporting a transcellular rather than paracellular mechanism of barrier crossing.

Both serovars required functional SPI-1 and SPI-2 for efficient translocation, consistent with the established roles of these type III secretion systems in epithelial invasion, intracellular survival, and transmigration ^15^. Disruption of SPI-1 led to reduced entry of both serovars, whereas disruption of SPI-2 significantly altered STm but not SPA invasion. However, the dependence on SPI-1 for invasion appeared more pronounced in STm, whereas SPA retained residual invasion capacity, suggesting that SPA may use additional or less SPI-1-dependent entry routes. This is consistent with findings that SPA expresses lower levels of SPI-1 genes than STm^16^. The requirement for SPI-2 during translocation, despite its limited effect on initial invasion, suggests that SPI-2 may support intracellular transport, vacuolar remodeling, or exocytosis from the epithelium and is in line with previously published data ^15^.

Our data also highlight the critical contribution of flagella to epithelial translocation. Absence of flagella in both STm and SPA strongly reduced translocation, indicating that flagella are essential for both serovars to navigate the mucus layer, approach the epithelium, and position at permissive entry sites. This is consistent with previous reports demonstrating the importance of flagella for STm and SPA gut colonization and entry into epithelial cells^17^ ^18^ ^19,20^. Recent work has shown that SPA can be motile inside host cells and uses flagella-associated functions during its intracellular phase^8^. The complete loss of translocation at 4 °C further demonstrates that barrier crossing requires active, temperature-dependent host processes such as endocytosis, vesicular trafficking, and cytoskeletal remodeling, as well as bacterial motility. These findings emphasize that efficient epithelial traversal by both STm and SPA is an active, host-supported process rather than a consequence of passive paracellular passage.

*Salmonella* serovars can express a diverse array of fimbrial and non-fimbrial adhesins^21^. However, under standard laboratory conditions in LB medium, expression is predominantly limited to Type 1 fimbriae and the SPI-4-encoded giant adhesin SiiE^22,23^. Both STm and SPA harbor the genetic loci encoding these adhesins. We previously demonstrated that the *fim* operons of STm and SPA are expressed in LB medium but are downregulated upon intracellular infection^21^. In STm, SiiE is essential for binding to the apical membrane of polarized epithelial cells, facilitating the broad invasion pattern we observed^24,25^. Although SPA also encodes SiiE, it contains a large deletion of ten bacterial Ig domain repeats compared to STm SiiE^26^. The functional consequences of this smaller SiiE protein for host cell interaction remain unknown. Future studies should elucidate the role of adhesins in the differential interactions of STm and SPA with the host epithelium.

These observations are consistent with transcriptomic studies showing that intracellular SPA and STm differ markedly in the expression of SPI-1, motility, chemotaxis, and metabolic pathways. For example, Cohen et al. reported that intracellular SPA maintains higher expression of SPI-1 and flagellar/chemotaxis genes and is frequently cytosolic and motile, whereas STm tends to repress SPI-1 and remain within *Salmonella*-containing vacuoles ^8^. Such regulatory differences may contribute to the distinct behavior of the serovars to cross the human epithelium.

### Serovar-Specific IL-18 Responses in Human Intestinal Epithelial Cells

STm induced significantly higher IL-18 levels than SPA in organoid-derived human intestinal epithelial monolayers, indicating serovar-specific modulation of epithelial innate immune pathways. IL-18 is a proinflammatory cytokine that is constitutively expressed as an inactive precursor in intestinal epithelial cells and requires inflammasome-dependent cleavage for secretion ^27,28^. In human intestinal epithelial cells, STm has been shown to trigger IL-18 processing through an SPI-1-dependent mechanism involving inflammatory caspases, including caspase-4, and Gasdermin D-mediated pore formation^13^ ^14^. Consistent with these findings, a recent study using engineered immunocompetent human intestinal tissues demonstrated that STm-infected epithelial cells initiate an IL-18 signaling axis that subsequently activates tissue-resident cytotoxic T cells, further supporting epithelial IL-18 as an important component of the human intestinal response to intracellular STm infection^29^.

The stronger IL-18 response to STm observed here may therefore reflect more robust activation of epithelial inflammasome signaling, potentially linked to its broad surface-associated invasion and actin remodeling. In contrast, SPA, despite efficient invasion and translocation, induced little IL-18. This is consistent with typhoidal adaptations that reduce inflammatory recognition; for example, FepE-dependent very-long O-antigen chains have been reported to attenuate inflammasome activation and pyroptotic cell death in human macrophages ^30^. Whether this mechanism operates similarly in intestinal epithelial cells remains to be established. The dissociation between SPA’s high barrier-crossing efficiency and its low IL-18 induction indicates that epithelial inflammatory activation is not simply proportional to bacterial entry, but is shaped by serovar-specific localization, surface structures, and host pathway usage.

### Dynamin-dependent versus Ras–ARF6–dependent translocation

Our inhibitor experiments provide evidence that STm and SPA rely on different host endocytic and trafficking machineries for epithelial translocation. Pretreatment with dynasore, a reversible inhibitor of dynamin GTPase activity that blocks dynamin-dependent vesicle scission and clathrin-mediated endocytosis^31^, markedly reduced STm translocation but had no detectable effect on SPA. Because dynasore had little effect on invasion of either serovar, the observed reduction in STm translocation is most likely relevant to the transcytotic step rather than to initial bacterial entry. This pattern is consistent with a model in which STm uses SPI-1 effectors to induce actin-dependent membrane ruffling followed by dynamin-dependent transcytotic trafficking ^6,32^.

These findings should not be interpreted in a way that STm translocation in polarized intestinal epithelial cells proceeds exclusively through the classical trigger invasion accompanied by membrane ruffling. Fattinger et al. demonstrated that, in the intact murine intestinal epithelium, STm can enter absorptive epithelial cells through a distinct “discreet invasion” mechanism characterized by localized microvillar remodeling, strong dependence on SPI-1 and SipA, and an absence of expansive membrane ruffles ^33^. Moreover, STm invasion is dynamically self-limiting: SopE2-dependent activation of Cdc42–N-WASP can render infected cells increasingly refractory to additional bacterial uptake, whereas SopA counteracts this inhibitory pathway during early invasion^34^. Together, these observations emphasize that STm entry is highly dependent on epithelial context and involves temporally coordinated actin-remodeling and membrane-scission processes rather than a single fixed endocytic pathway.

In contrast to STm, SPA invasion and translocation were inhibited by rasarfin, which interferes with Ras/ARF6 GTPase activation and thereby blocks clathrin-independent, dynamin-independent endocytic and recycling pathways ^12,35^. This indicates that SPA exploits a Ras–ARF6–dependent, dynamin-independent route for epithelial crossing. ARF6 is known to regulate apical membrane recycling and clathrin-independent endocytosis in polarized epithelia and has been implicated in the uptake or trafficking of other intracellular pathogens including *Shigella flexneri*^36^, *Chlamydia* spp^37^., and *Rickettsia typhi*^38^. Thus, although SPA also requires functional SPI-1 and SPI-2 for efficient barrier crossing, it appears to exploit a host trafficking route that is distinct from the classical dynamin-dependent pathway used by STm. The lack of effect of colchicine and dynarrestin treatments further suggests that *Salmonella* translocation does not rely on canonical microtubule-dependent or dynein-mediated retrograde transport under our experimental conditions. Together, these data indicate that STm and SPA use mechanistically distinct host pathways to traverse the intestinal epithelium which are also distinct from the pathways used by *L. monocytogene*s ^10^.

### Mucus targeting, spatial localization, and “stealth” translocation by SPA

Confocal and electron microscopy revealed distinct serovar-specific spatial strategies at the epithelial surface. STm was broadly distributed across the epithelium and mucus, with bacteria readily detected on cells with brush border and associated with membrane ruffling. In contrast, SPA was predominantly localized within MUC2-positive goblet-cell-associated mucus regions, with limited direct binding to non-goblet epithelial surfaces. Consistent with this, SBF-SEM showed STm within individual single-bacterium vacuoles at sites of membrane ruffling, whereas SPA was enclosed as multi-bacterial clusters within single large compartments inside goblet cells. This mucus-biased localization of SPA is particularly relevant considering growing evidence that *Salmonella* entry is spatially organized within the intestinal epithelium. In the murine gut, discrete STm invasion events preferentially occur at apicolateral regions near cell–cell junctions and are approximately five-fold enriched in absorptive epithelial cells neighboring goblet cells, demonstrating that the local epithelial cell neighborhood strongly influences sites of bacterial entry ^33^. In addition, goblet cell–associated antigen passages (GAPs) provide a physiological route for the transfer of luminal material across the epithelium, and Kulkarni et al. demonstrated that these passages can contribute to STm access to underlying tissues ^39^. Notably, during STm infection, GAP formation is actively suppressed through IL-1β-dependent signaling, thereby limiting bacterial dissemination ^39^. Together, these findings establish that mucus- and goblet-cell-associated epithelial microdomains are biologically relevant sites that control *Salmonella* interaction with and passage across the intestinal barrier. Our data indicate that SPA may exploit these mucus-associated microdomains in a manner distinct from STm. The preferential localization of SPA within mucus, together with its dependence on Ras–ARF6 signaling, supports a model in which SPA is taken up via apical clathrin-independent endocytic or transcytotic pathways that engage mucus-associated bacteria, allowing efficient barrier crossing. This strategy is consistent with the overall pathogenesis of typhoidal serovars, which cause systemic infection with minimal intestinal inflammation, in contrast to the pronounced colitis typical of STm infections ^40,41,42^. By avoiding extensive membrane ruffling, epithelial damage, and IL-18 production, SPA may evade early immune detection and gain more efficient access to the lamina propria and systemic compartments.

## Conclusions

Taken together, our data support a model in which STm and SPA adopt different infection strategies at the intestinal epithelial interface. STm behaves as a broadly invasive, inflammatory serovar: it contacts diverse epithelial cells, induces actin remodeling, uses dynamin-dependent translocation, and triggers a strong IL-18 response. SPA behaves as a stealthy, mucus-associated serovar: it preferentially engages goblet-cells, is internalized as multi-bacterial clusters within single large vacuoles in goblet cells, uses a Ras–ARF6-dependent dynamin-independent route, and induces little IL-18 despite efficient barrier crossing. This divergence likely reflects adaptation to different ecological niches and disease strategies. STm, a non-typhoidal serovar with a broad host range, benefits from inflammation and epithelial disruption, which can enhance nutrient availability and competitive fitness in the gut^43,44^. SPA, as a human-restricted typhoidal pathogen, may benefit from silent translocation and rapid systemic dissemination while minimizing local intestinal inflammation ^8,45,46^. Using polarity-controlled human enteroids, McKenna et al. ^47^ recently described a chemotactic pre-invasion stage: STm is attracted to apical and repelled from basolateral epithelial surfaces, while *S.* Typhi and SPA show opposite tropism via Aer/Tcp chemoreceptors. Our data align with these findings as SPA was rarely attached to brush border-bearing cells and instead embedded in dense mucus, consistent with active apical repulsion. The chemotactic pre-invasion tropism ^47^ and the cell-type-specific entry route described here represent complementary layers of the same strategy. These findings highlight how subtle differences in virulence regulation and host pathway usage can reshape pathogen behavior and disease outcome, and they provide a mechanistic basis for the distinct epithelial interactions of typhoidal versus non-typhoidal *Salmonella*.

## Material and Methods

### Bacterial Strains and Culture Conditions

Wild-type STm (14028s) (SGSC (Salmonella Genetic Stock Center)), STm *invC*^48^, *ssaV*^49^, SPA (45157)^50^, SPA *invA*^51^, SPA *ssaR*^52^ and their respective mutant strains were used in this study. *Escherichia coli* (ORN172) strains were included as controls where indicated. All bacterial strains were grown overnight at 37 °C under microaerobic conditions in 10 ml lysogeny broth (LB) without shaking.

### Translocation Assay

Human intestinal epithelial monolayers were infected apically with 2 × 10⁷ bacteria in 100 μL volume. After 30 min of incubation at 37 °C, medium from the basal compartment was collected to assess bacterial translocation. The basal media was plated on LB agar to quantify translocated bacteria.

### Invasion Assay

To determine intracellular invasion, 30 min after infection, both apical and basal compartments were washed three times with PBS and subsequently treated with gentamicin (100 μg/mL) for 30 min at 37 °C to kill extracellular bacteria. Following gentamicin treatment, monolayers were washed three times with PBS and 200 μL of cell lysis buffer (1 % Triton® X 100 (Sigma), 0.1 % SDS (AppliChem), in PBS (Gibco)) was added to the apical chamber. The lysates were plated on LB agar to determine the number of internalized bacteria.

### Inhibitor Treatment

To investigate the involvement of host cellular pathways in bacterial translocation and invasion, a panel of small-molecule inhibitors was used. Differentiated epithelial monolayers were pretreated for 2 hours with dynasore at a final concentration of 80 μM (Sigma-Aldrich), rasarfin at 50 μM (Sigma-Aldrich), colchicine at 10 μM (Sigma-Aldrich), dynarrestin at 50 μM (MedChemExpress). After the 2-hour pretreatment with the indicated compounds, bacterial infection of the monolayers was performed as described above.

### Human Intestinal Epithelial Organoid Culture and Differentiation into Monolayers

Primary human colonic organoids (colonoids) were cultivated as described^53^. Briefly, approximately 100 intestinal crypts were resuspended in 55 μL of ice-cold Matrigel (Corning) and mixed with 25 μL of organoid culture medium (Advanced DMEM/F12 supplemented with 2 mM GlutaMAX (Gibco), 50% L-WRN conditioned medium (produced from L-WRN cells (ATCC CRL3276) secreting Wnt3a, R-spondin-3 and Noggin), 10 mM HEPES, B27 supplement (Gibco #17504-044), 50 ng/mL recombinant EGF (Peprotech #315-09), 1 mM N-acetyl-L-cysteine (Sigma #A7250), 10 µM Y-27632 (Tocris #1254) – used only during the first two days after isolation or splitting, 500 nM A83-01 (Tocris #2939), 10 µM SB202190 (Tocris #1264), 10 nM Gastrin I (Tocris #3006). An 80 μL droplet of this mixture was placed at the center of each well in a pre-warmed 24-well tissue culture plate. Plates were incubated at 37 °C with 5% CO₂ for 30 min to allow for complete polymerization of the Matrigel. Wells were subsequently overlaid with 500 μL of organoid medium and incubated for expansion.

To generate 2D monolayers, mature 3D organoids were first dissociated. Organoids were harvested in ice-cold PBS, centrifuged at 1500 rpm for 10 min at 4 °C, and resuspended in 1 mL of warm 0.05% trypsin/EDTA. After 5 min incubation at 37 °C in a water bath, organoids were mechanically dissociated by repeated pipetting and washed with ice-cold DMEM containing 10% fetal calf serum. The resulting cell suspensions were resuspended in monolayer seeding medium composed of Advanced DMEM/F12 supplemented with 50% L-WRN conditioned medium, 20% fetal bovine serum (FBS), 2 mM L-glutamine, 100 U/mL penicillin, 0.1 mg/mL streptomycin, 10 µM Y-27632, and 50 ng/mL rm-EGF.

Cells were seeded at a density of 1 × 10⁵ cells per insert onto 6.5 mm diameter Transwell inserts (Corning, polyester membrane, 3 µm pore size) pre-coated with Matrigel diluted 1:40 in PBS and incubated at 37 °C for 24 hours. Medium was replaced every two days. Barrier integrity was monitored by measuring transepithelial electrical resistance (TEER) using an EVOM2 volt-ohmmeter (Millipore). On day 11 post-seeding, the culture medium was switched to differentiation medium containing Advanced DMEM/F12, 5% L-WRN conditioned medium, 20% FBS, 2 mM L-glutamine, 50 ng/mL rm-EGF, and 5 μM DAPT. Differentiation medium was changed daily for two additional days, during which TEER was also measured to confirm monolayer maturation. By day 14 post-seeding, the cell number reached approximately 3 × 10⁵ cells per insert. Differentiated monolayers were used for infection experiments with wild-type and mutant strains.

### Mouse Intestinal Epithelial Organoids and Monolayers

Mouse intestinal epithelial organoids and organoid-derived monolayers were cultured essentially as described^54^. For 3D organoid culture, mouse organoid medium consisted of Advanced DMEM/F12 supplemented with 2 mM GlutaMAX (Gibco), 50% L-WRN conditioned medium, 10 mM HEPES, 1× B27 supplement (Gibco #17504-044), 50 ng/mL recombinant mouse EGF (PeproTech #315-09), and 1 mM N-acetyl-L-cysteine (Sigma-Aldrich #A7250). Y-27632 (10 µM; Tocris #1254) was added during the first two days following crypt isolation or organoid splitting. Penicillin (100 U/mL) and streptomycin (100 µg/mL) were included where indicated.

For generation of 2D monolayers, mature mouse organoids were dissociated and seeded onto Matrigel-coated Transwell inserts as described above for human organoid-derived monolayers. Mouse intestinal epithelial monolayers were maintained for 6 days before switching to differentiation medium for an additional 2 days. Differentiated mouse intestinal epithelial monolayers were subsequently used for bacterial infection experiments.

### Microinjection of Intestinal Epithelial Organoids

For microinjection experiments, mature differentiated intestinal organoids were prepared 1–2 days prior to injection. Organoids were mechanically split and seeded onto glass coverslips such that each coverslip contained approximately 20 organoids per well. Organoids were evenly distributed across the coverslip and incubated at 37 °C with 5% CO₂ to allow recovery and stabilization prior to microinjection. One milliliter of each overnight microaerobically grown culture was collected and centrifuged at 5,000 × g for 5 min. The bacterial pellet was resuspended in 1 mL of phenol red solution to aid visualization during injection. For microinjection, 10 μL of the bacterial suspension was loaded into a pulled glass microinjection needle. Individual organoids were injected into the lumen under microscopic guidance using a microinjection system. Following injection, organoids were returned to standard culture conditions (37 °C, 5% CO₂) and incubated for the indicated times prior to downstream analyses.

### Quantification of IL-1β and IL-18 by ELISA

Differentiated human intestinal epithelial monolayers were infected apically with STm or SPA, while non-infected monolayers served as controls. After 30 min of infection, the monolayers were washed three times to remove extracellular bacteria and incubated with medium containing 100 µg/mL gentamicin for 30 min. Subsequently, the monolayers were washed three times and maintained in medium containing 10 µg/mL gentamicin. At 24 h post-infection, apical supernatants were collected and used for cytokine quantification. IL-1β and IL-18 concentrations were determined using DuoSet™ ELISA Sets (R&D Systems/Bio-Techne) according to the manufacturer’s protocol. Cytokine concentrations were calculated from the corresponding standard curves and expressed as pg/mL.

### Immunofluorescence

Infected epithelial monolayers and organoid-derived monolayers were fixed in 4% paraformaldehyde (PFA) for 30 min at room temperature. Following fixation, cells were washed three times with PBS and blocked in 2% normal goat serum (NGS) for 30 min to reduce non-specific antibody binding. Samples were incubated with the following fluorescently labeled reagents and antibodies: anti-MUC2 antibody (abcam, ab272692), WGA–rhodamine (wheat germ agglutinin, Vector Laboratories, RL-1022), phalloidin (Santa Cruz Biotech, sc-363796), DAPI (for nuclear staining), and an anti-*Salmonella* antibody for bacterial detection (Meridian Life Science, C86309M). Fluorescently labeled secondary antibodies were purchased from Thermo Fisher Scientific.

### Immunofluorescence Staining of 3D Intestinal Organoids

For whole-mount immunostaining of 3D human colonic organoids, they were fixed in 4% paraformaldehyde (PFA) prepared in Ca²⁺/Mg²⁺-containing PBS for 30 min to 1 hour at RT protected from light. Following fixation, organoids were gently washed several times with PBS. Permeabilization and blocking were carried out using a solution of 3% BSA and 1% Triton X-100 PBS and 2% normal goat serum (NGS). Blocking was performed for at least 2 hours at RT or overnight at 4 °C. Primary antibodies were diluted in the same blocking buffer and applied to the organoids overnight at 4 °C, without an intermediate wash step. After primary antibody incubation, organoids were washed with PBS. Fluorophore-conjugated secondary antibodies were diluted in blocking solution and incubated overnight at 4 °C, then washed with PBS and mounted using ProLong™ Diamond Antifade Mounting medium (Thermo Fisher Scientific) prior to imaging. Confocal microscopy was performed using Zeiss Airyscan 980 or Leica DMi8 system. For quantification of STm or SPA association with Muc2 positive cells, 10 fields of view (FOVs) per condition were evaluated. Total cells were counted by the number of nuclei present and Muc2+ cells were counted as the number of cells which stained positive for Muc2. Bacteria were counted as being associated with Muc2+ or Muc2- cells, respectively, and the percentage of total bacteria per Muc2+ cells was calculated.

### Lucifer Yellow Permeability Assay

To assess epithelial barrier permeability, a Lucifer Yellow dye flux assay was performed. Monolayers cultured on Transwell inserts were incubated with Lucifer Yellow at a final concentration of 500 μM. 100 μL of the dye solution was added to the apical compartment, and cells were incubated for 30 min at 37 °C. Following incubation for indicated times, 50 μL of medium was collected from the basolateral compartment to quantify paracellular flux. Fluorescence intensity was measured using a plate reader with excitation/emission wavelengths of 428/536 nm. Increased fluorescence in the basolateral compartment was interpreted as an indicator of reduced barrier integrity and increased epithelial permeability. All measurements were performed in technical replicates, and results were normalized against background fluorescence of untreated control monolayers.

### SEM

SEM sample preparation was done as previously described with two slight modifications^55^. Monolayers infected for 30 min with STm and SPA, respectively. After fixation (0.1 M HEPES, 10 mM CaCl2, 10 mM MgCl2 and 0.09 M sucrose, ph 6.9 with 5% formaldehyde and 2% glutaraldehyde) and washing (20 mM TRIS, 2 mM EDTA, pH 7,0), dehydration was done with graded series of ethanol instead of acetone. In addition, critical point drying was performed with an automated CPD300 (Leica Microsystems). After sputter coating with gold-palladium, samples were examined with a field emission scanning electron microscope Zeiss Merlin (Carl Zeiss, Oberkochen) operated with an acceleration voltage of 5kV. For quantification of bacteria-associated membrane ruffles, scanning electron microscopy (SEM) images of intestinal epithelial monolayers infected with STm or SPA were analyzed. A total of 12 fields of view (FOVs) per condition were evaluated. Bacteria-associated membrane ruffles were manually counted in each FOV, and the results were expressed as the number of bacteria-associated ruffles per FOV.

### SBF-SEM

Human intestinal epithelial monolayers, cultivated on Transwell inserts as described above, were infected with STm or SPA for 30 min and fixed in 2.5% glutaraldehyde in 0.2 M HEPES buffer (Thermo Scientific Chemicals, #J67485.AE), pH 7.2, washed with 0.1 M cacodylate buffer (Science Services, #E11652), and processed via an adapted version of the NCMIR rOTO protocol^56,57^. Following overnight infiltration in 100% Epon 812 (hard formula; Merck/Sigma-Aldrich, #45359-1EA-F) and a further 2 h in fresh 100% Epon, Transwell membranes were removed from the resin, briefly blotted on absorbent paper to remove excess Epon, and placed onto ACLAR embedding film (Plano, #10501-10) for polymerization (60°C, 48 h). Membrane pieces were then glued onto SBF-SEM stubs using two-component conductive silver epoxy (Microtonano, #AG29D) and oriented for cross-sectional imaging, after which they were sputter-coated with 5nm gold. Samples were imaged on a 3View2XP (Gatan) stage in a JSM-7200F (JEOL) SEM at 3.1 kV, a 5 nm (xy) pixel size with 40 nm slice thickness, and a dwell time of ∼3 µs. Acquired image stacks were aligned, filtered, and manually segmented in Microscopy Image Browser (Version 2.84)^58^. Prior to import into Amira 3D (Version 2022.1, Thermo Fisher) for three-dimensional visualization and analysis, stacks were binned to reduce file size and improve processing speed.

## Ethics statement

Approval for the use of human tissue was obtained by the Ethics committee of Hannover Medical School and patients gave their informed consent (approval# 3082–2016). All procedures involving animals were performed in accordance with the European Directive 2010/63/EU and German animal welfare legislation (§4, approval number 2015/104). Animals were housed at the Central Animal Facility of Hannover Medical School under specific pathogen-free conditions. Mice were used for the isolation of primary cells required for the establishment intestinal organoids.

## Statistical analysis

Statistical analyses and data visualization were performed using GraphPad Prism version 8.4.3 (GraphPad Software, San Diego, CA, USA). Data are presented as SuperPlots^59^ to visualize both intra- and inter-experimental variability. Small, lightly colored symbols represent individual technical replicates, whereas larger, darker symbols represent the mean of the corresponding independent experiment. Different symbol shapes and colors distinguish independent experiments. Horizontal black lines indicate the overall mean of the independent experiment means. Statistical analyses were performed using the means of independent experiments. Comparisons between two groups were performed using a paired or ratio paired Student’s t-test, whereas comparisons of multiple groups against a common control were performed using one-way repeated-measures analysis of variance (ANOVA) followed by Tukey’s or Dunnett’s multiple comparisons test as indicated. The number of independent experiments and the statistical tests applied are specified in the respective figure legends. A p-value of less than 0.05 was considered statistically significant. Statistical significance is denoted as follows: *p < 0.05, **p < 0.01, ***p < 0.001, and ****p < 0.0001; ns, not significant.

## Acknowledgments

We would like to thank Carola Giersch for artwork designing the graphical abstract. We would also like to thank Ina Brentrop for SEM sample preparation, Erik Jaeger for his expertise in SBF-SEM sample processing and Erin C. Boyle for critical review of the manuscript.

## Author contributions

CRediT: Reza Naderi: Conceptualization, Formal analysis, Investigation, Methodology, Validation, Visualization, Writing – original draft, Writing – review & editing; Leonhard Breitsprecher: Investigation, Methodology, Validation, Visualization, Writing – original draft, Writing – review & editing; Katrin Künnemann: Investigation, Methodology, Writing – review & editing; Mathias Müsken: Investigation, Methodology, Validation, Visualization, Writing – review & editing; Manfred Rohde: Investigation, Methodology, Validation, Visualization, Writing – review & editing; Eva J. Wunschel: Investigation, Methodology, Validation, Writing – review & editing; Benjamin Heidrich: Resources, Validation, Writing – review & editing; Ohad Gal-Mor: Resources, Validation, Writing – review & editing; Michael Hensel: Funding acquisition, Conceptualization, Project administration, Resources, Supervision, Validation, Writing – review & editing; Ralph Goethe: Funding acquisition, Conceptualization, Project administration, Resources, Supervision, Validation, Writing – original draft, Writing – review & editing; Guntram A. Grassl: Funding acquisition, Conceptualization, Project administration, Resources, Supervision, Validation, Writing – original draft, Writing – review & editing.

## Funding

This work was funded by the German Research Foundation (DFG) grant GR 2666/13-1 and zukunft.niedersachsen (Federal State of Lower Saxony), R2N.Micro-Replace-Systems to GAG, DFG grant GO 983/8-1 to RG, and DFG SFB 1557 (467522186) and SPP 2225 (422048538) to MH and LB.

## Declaration of Interest Statement

The authors declare no competing interest.

## Notes

### Competing Interest Statement

The authors have declared no competing interest.

## References

1. Xie, L. et al. Paratyphoid Fever A: Infection and Prevention. Frontiers in Microbiology vol. 13. 10.3389/fmicb.2022.945235 (2022).

2. Marchello, C. S., Birkhold, M. & Crump, J. A. Complications and mortality of typhoid fever: A global systematic review and meta-analysis. Journal of Infection 81, (2020).

3. Gal-Mor, O., Boyle, E. C. & Grassl, G. A. Same species, different diseases: How and why typhoidal and non-typhoidal Salmonella enterica serovars differ. Frontiers in Microbiology vol. 5. 10.3389/fmicb.2014.00391 (2014).

4. Coluzzi, C., Piscon, B., Dérozier, S., Chiapello, H. & Gal-Mor, O. Comparative genomics of Salmonella enterica serovars Paratyphi A, Typhi and Typhimurium reveals distinct profiles of their pangenome, mobile genetic elements, antimicrobial resistance and defense systems repertoire. Virulence 16, (2025).

5. Hansen-Wester, I. & Hensel, M. Salmonella pathogenicity islands encoding type III secretion systems. Microbes and Infection vol. 3. 10.1016/S1286-4579(01)01411-3 (2001).

6. Patel, J. C. & Galán, J. E. Manipulation of the host actin cytoskeleton by Salmonella - All in the name of entry. Current Opinion in Microbiology vol. 8. 10.1016/j.mib.2004.09.001 (2005).

7. Jennings, E., Thurston, T. L. M. & Holden, D. W. Salmonella SPI-2 Type III Secretion System Effectors: Molecular Mechanisms And Physiological Consequences. Cell Host and Microbe vol. 22. 10.1016/j.chom.2017.07.009 (2017).

8. Cohen, H. et al. Intracellular Salmonella Paratyphi A is motile and differs in the expression of flagellachemotaxis, SPI-1 and carbon utilization pathways in comparison to intracellular S. Typhimurium. PLoS Pathog. 18, (2022).

9. Scharte, F., Franzkoch, R. & Hensel, M. Flagella-mediated cytosolic motility of Salmonella enterica Paratyphi A aids in evasion of xenophagy but does not impact egress from host cells. Mol. Microbiol. 121, (2024).

10. Kim, M., Fevre, C., Lavina, M., Disson, O. & Lecuit, M. Live Imaging Reveals Listeria Hijacking of E-Cadherin Recycling as It Crosses the Intestinal Barrier. Current Biology 31, (2021).

11. Höing, S. et al. Dynarrestin, a Novel Inhibitor of Cytoplasmic Dynein. Cell Chem. Biol. 25, (2018).

12. Giubilaro, J. et al. Discovery of a dual Ras and ARF6 inhibitor from a GPCR endocytosis screen. Nature Communications 12, (2021).

13. Knodler, L. A. et al. Noncanonical inflammasome activation of caspase-4/caspase-11 mediates epithelial defenses against enteric bacterial pathogens. Cell Host Microbe 16, (2014).

14. Naseer, N. et al. Salmonella enterica Serovar Typhimurium Induces NAIP/NLRC4-And NLRP3/ASC-Independent, Caspase-4-Dependent Inflammasome Activation in Human Intestinal Epithelial Cells. Infect. Immun. 90, (2022).

15. Fulde, M. et al. SPI2 T3SS effectors facilitate enterocyte apical to basolateral transmigration of Salmonella-containing vacuoles in vivo. Gut Microbes 13, (2021).

16. Elhadad, D. et al. Differences in host cell invasion and Salmonella pathogenicity island 1 expression between Salmonella enterica serovar Paratyphi A and nontyphoidal S. Typhimurium. Infect. Immun. 84, (2016).

17. Elhadad, D., Desai, P., Rahav, G., McClelland, M. & Gal-Mor, O. Flagellin is required for host cell invasion and normal Salmonella pathogenicity island 1 expression by Salmonella enterica serovar Paratyphi A. Infect. Immun. 83, (2015).

18. Horstmann, J. A. et al. Methylation of Salmonella Typhimurium flagella promotes bacterial adhesion and host cell invasion. Nature Communications 11, (2020).

19. Schmitt, C. K. et al. Absence of all components of the flagellar export and synthesis machinery differentially alters virulence of Salmonella enterica serovar typhimurium in models of typhoid fever, survival in macrophages, tissue culture invasiveness, and calf enterocolitis. Infect. Immun. 69, (2001).

20. Fàbrega, A. & Vila, J. Salmonella enterica serovar Typhimurium skills to succeed in the host: Virulence and regulation. Clinical Microbiology Reviews vol. 26. 10.1128/CMR.00066-12 (2013).

21. Wagner, C. & Hensel, M. Adhesive mechanisms of salmonella enterica. Adv. Exp. Med. Biol. 715, (2011).

22. Hansmeier, N. et al. Functional expression of the entire adhesiome of Salmonella enterica serotype Typhimurium. Sci. Rep. 7, (2017).

23. Humphries, A. D. et al. The use of flow cytometry to detect expression of subunits encoded by 11 Salmonella enterica serotype Typhimurium fimbrial operons. Mol. Microbiol. 48, (2003).

24. Wagner, C., Barlag, B., Gerlach, R. G., Deiwick, J. & Hensel, M. The Salmonella enterica giant adhesin SiiE binds to polarized epithelial cells in a lectin-like manner. Cell. Microbiol. 16, (2014).

25. Lorkowski, M., Felipe-López, A., Danzer, C. A., Hansmeier, N. & Hensel, M. Salmonella enterica invasion of polarized epithelial cells is a highly cooperative effort. Infect. Immun. 82, (2014).

26. Yu, M. et al. A systematic survey of type I secretion systems and their substrate proteins in Salmonella. Virulence 16, (2025).

27. Zhu, Q. & Kanneganti, T.-D. Cutting Edge: Distinct Regulatory Mechanisms Control Proinflammatory Cytokines IL-18 and IL-1β. The Journal of Immunology 198, (2017).

28. Winsor, N. J., Ranger, A., Singh, O., Philpott, D. J. & Girardin, S. E. New Perspectives on Paracrine IL-18 Signaling in the Intestinal Epithelium. DNA and Cell Biology vol. 44. 10.1177/10445498251370142 (2025).

29. Lopez-Sandoval, R., et al. Host-microbe interactions in engineered immunocompetent human gut tissues. Nature 10.1038/S41586-026-11292-Y (2026)

30. Mylona, E. et al. Very long O-antigen chains of Salmonella Paratyphi A inhibit inflammasome activation and pyroptotic cell death. Cell. Microbiol. 23, (2021).

31. Macia, E. et al. Dynasore, a Cell-Permeable Inhibitor of Dynamin. Dev. Cell 10, (2006).

32. Boddy, K. C. et al. Salmonella effector SopD promotes plasma membrane scission by inhibiting Rab10. Nature Communications 12, (2021).

33. Fattinger, S. A. et al. Salmonella Typhimurium discreet-invasion of the murine gut absorptive epithelium. PLoS Pathog. 16, (2020).

34. Davidson, A., Hume, P. J., Greene, N. P. & Koronakis, V. Salmonella invasion of a cell is self-limiting due to effector-driven activation of N-WASP. iScience 26, (2023).

35. D’Souza-Schorey, C. & Chavrier, P. ARF proteins: Roles in membrane traffic and beyond. Nature Reviews Molecular Cell Biology vol. 7. 10.1038/nrm1910 (2006).

36. Garza-Mayers, A. C., Miller, K. A., Russo, B. C., Nagda, D. V. & Goldberg, M. B. Shigella flexneri regulation of ARF6 activation during bacterial entry via an IpgD-mediated positive feedback loop. mBio 6, (2015).

37. Balañá, M. E. et al. ARF6 GTPase controls bacterial invasion by actin remodelling. J. Cell Sci. 118, (2005).

38. Rennoll-Bankert, K. E. et al. RalF-mediated activation of Arf6 controls Rickettsia typhi invasion by co-opting phosphoinositol metabolism. Infect. Immun. 84, (2016).

39. Kulkarni, D. H. et al. Goblet cell associated antigen passages are inhibited during Salmonella typhimurium infection to prevent pathogen dissemination and limit responses to dietary antigens article. Mucosal Immunol. 11, (2018).

40. Abuaita, B. H. et al. Comparative transcriptional profiling of the early host response to infection by typhoidal and non-typhoidal Salmonella serovars in human intestinal organoids. PLoS Pathog. 17, (2021).

41. Raffatellu, M., Wilson, R. P., Winter, S. E. & Bäumler, A. J. Clinical pathogenesis of typhoid fever. Journal of infection in developing countries vol. 2. 10.3855/jidc.219 (2008).

42. Dougan, G. & Baker, S. Salmonella enterica serovar typhi and the pathogenesis of typhoid fever. Annual Review of Microbiology vol. 68. 10.1146/annurev-micro-091313-103739 (2014).

43. Winter, S. E. et al. Gut inflammation provides a respiratory electron acceptor for Salmonella. Nature 467, (2010).

44. Baümler, A. J. & Sperandio, V. Interactions between the microbiota and pathogenic bacteria in the gut. Nature vol. 535. 10.1038/nature18849 (2016).

45. Crump, J. A. & Mintz, E. D. Global trends in typhoid and paratyphoid fever. Clinical Infectious Diseases vol. 50. 10.1086/649541 (2010).

46. Hiyoshi, H., Tiffany, C. R., Bronner, D. N. & Bäumler, A. J. Typhoidal Salmonella serovars: ecological opportunity and the evolution of a new pathovar. FEMS microbiology reviews vol. 42. 10.1093/femsre/fuy024 (2018).

47. Mckenna, J. A., et al. Generalist and human-restricted Salmonella evolved divergent human intestinal epithelial cell tropism. Nature Communications Article in Press 1234567890, 1234567890.

48. Gerlach, R. G. et al. Cooperation of Salmonella pathogenicity islands 1 and 4 is required to breach epithelial barriers. Cell. Microbiol. 10, (2008).

49. Noster, J. et al. Proteomics of intracellular Salmonella enterica reveals roles of Salmonella pathogenicity island 2 in metabolism and antioxidant defense. PLoS Pathog. 15, (2019).

50. Gal-Mor, O. et al. Molecular and cellular characterization of a Salmonella enterica serovar paratyphi A outbreak strain and the human immune response to infection. Clinical and Vaccine Immunology 19, (2012).

51. Elhadad, D., McClelland, M., Rahav, G. & Gal-Mor, O. Feverlike temperature is a virulence regulatory cue controlling the motility and host cell entry of typhoidal Salmonella. Journal of Infectious Diseases 212, (2015).

52. Reuter, T., Scharte, F., Franzkoch, R., Liss, V. & Hensel, M. Single cell analyses reveal distinct adaptation of typhoidal and non-typhoidal Salmonella enterica serovars to intracellular lifestyle. PLoS Pathog. 17, (2021).

53. Boyle, E. C., Wunschel, E. J. & Grassl, G. A. Salmonella enterica Infection of Human and Mouse Colon Organoid-Derived Monolayers. in Methods in Molecular Biology vol. 2427 (2022).

54. Suwandi, A. et al. Std fimbriae-fucose interaction increases Salmonella-induced intestinal inflammation and prolongs colonization. PLoS Pathog. 15, (2019).

55. Ruangkiattikul, N. et al. Type I interferon induced by TLR2-TLR4-MyD88-TRIF-IRF3 controls Mycobacterium abscessus subsp. abscessus persistence in murine macrophages via nitric oxide. International Journal of Medical Microbiology 309, (2019).

56. Deerinck, T. et al. Enhancing Serial Block-Face Scanning Electron Microscopy to Enable High Resolution 3-D Nanohistology of Cells and Tissues. Microscopy and Microanalysis 16, (2010).

57. Hua, Y., Laserstein, P. & Helmstaedter, M. Large-volume en-bloc staining for electron microscopy-based connectomics. Nature Communications 6, (2015).

58. Belevich, I., Joensuu, M., Kumar, D., Vihinen, H. & Jokitalo, E. Microscopy Image Browser: A Platform for Segmentation and Analysis of Multidimensional Datasets. PLoS Biol. 14, (2016).

59. Lord, S. J., Velle, K. B., Dyche Mullins, R. & Fritz-Laylin, L. K. SuperPlots: Communicating reproducibility and variability in cell biology. Journal of Cell Biology vol. 219. 10.1083/JCB.202001064 (2020).

