## supplemental material for "Distinct human epithelial invasion and translocation pathways reveal divergent infection strategies of *Salmonella* Typhimurium and Paratyphi A"


#### Supplementary Figure Legends

**Figure S1: *S.* Typhimurium rapidly crosses the epithelial barrier before disrupting barrier integrity.** Human primary epithelial cells were seeded on Transwell filter inserts and cultivated for 13 days before infection with $2 \times 10^7$ STm or *E. coli*. **(A)** Quantification of STm (blue bars) recovered from the basal compartment of differentiated human intestinal epithelial monolayers at 0.5 h, 2 h, and 4 h post-infection, indicating rapid translocation across the epithelial barrier. **(B)** Transepithelial electrical resistance (TEER) measurements of STm-infected monolayers at the indicated time points. **(C)** Comparison of basal CFU recovery 30 min p.i. with STm or non-invasive *E. coli*. **(D)** TEER measurements of monolayers infected with STm or *E. coli* at 30 min p.i.. **(E)** Lucifer Yellow permeability assay at 30 min p.i. with STm or *E. coli* infection. Bars represent mean ± SEM; Data shown are from a representative experiment (N=2). Statistical significance is indicated as shown ($*p < 0.05$, $***p < 0.001$).

**Figure S2: Temperature regulates epithelial translocation of *S.* Typhimurium and *S.* Paratyphi A.** Differentiated human intestinal epithelial monolayers were infected with STm (A) or SPA (B) at either 37 °C or 4 °C to assess the temperature dependence of bacterial translocation. Translocation was quantified by enumerating colony-forming units (CFU) recovered from the basolateral compartment 30 min post-infection. Translocation of both serovars was significantly reduced at 4 °C compared with 37 °C. Data are presented as

SuperPlots from three independent experiments. Orange circles, blue squares, and green upward-pointing triangles represent the first, second, and third independent experiments, respectively. Small, lightly colored symbols represent individual technical replicates, whereas larger, darker symbols represent the mean of the corresponding independent experiment. Horizontal black lines indicate the overall mean of the independent experiment means. Statistical significance was determined using a ratio paired Student’s t-test on the means of independent experiments (N=3). *$p < 0.05$**.**

**Figure S3: Flagella contribute to translocation and invasion efficiency of *S.* Typhimurium and *S.* Paratyphi A in human intestinal epithelial monolayers.** Human primary intestinal epithelial monolayers were grown and differentiated for 13 days and infected with $2 \times 10^7$ CFU of *S.* Typhimurium (STm), *S.* Paratyphi A (SPA), or their isogenic flagellar mutants (Δ*fliC/fljB* in STm and Δ*fliC* in SPA). (A) Bacterial invasion was quantified using a gentamicin protection assay. Both flagellar mutants exhibited reduced invasion compared with their respective wild-type strains. (B) Bacterial translocation was quantified by enumerating colony-forming units (CFU) recovered from the basolateral compartment 30 min post-infection. Translocation was significantly reduced in the SPA flagellar mutant, whereas the reduction observed in the STm flagellar mutant did not reach statistical significance. Data are presented as SuperPlots from (N=3) independent experiments. Orange circles, blue squares, and green upward-pointing triangles represent the first, second, and third independent experiments, respectively. Small, lightly colored symbols represent individual technical replicates, whereas larger, darker symbols represent the mean of the corresponding independent experiment. Horizontal black lines indicate the overall mean of the independent experiment means. Statistical significance was determined using a ratio paired Student’s t-test on the means of independent experiments. *$p < 0.05$.

**Figure S4: Rapid intracellular trafficking and transcytosis of *Salmonella* across human intestinal epithelial monolayers.** Confocal microscopy analysis of *Salmonella* intracellular localization during epithelial transcytosis. Human intestinal epithelial monolayers were infected apically with STm or SPA. **AB, EF:** Monolayers were infected for 30 min followed by 30 min gentamicin treatment to eliminate extracellular bacteria before fixation. Under these conditions, remaining intracellular bacteria are predominantly localized to the upper (apical) regions of the cells, consistent with rapid completion of transcytosis and basolateral exit by a large fraction of bacteria. **CD, GH:** Monolayers were fixed immediately after 30 min of infection. Intracellular bacteria (green) are detected throughout the full apical–basal axis of the epithelial cells, indicating rapid intracellular trafficking shortly after entry. Cell nuclei are shown in blue, and the actin cytoskeleton is visualized in grayscale. Yellow boxes indicate regions shown at higher magnification in the corresponding zoomed images. Representative images from at least three independent experiments are shown. scale bar: 20 µm.

**Supplementary Video 1. Three-dimensional reconstruction of an *S.* Typhimurium invasion site in a human intestinal epithelial monolayer.** Human primary intestinal epithelial cells were seeded on Transwell filter inserts, cultivated for 13 days, infected with $2 \times 10^7$ STm for 30 min and processed for SBF-SEM. The video shows a cross-sectional (transverse) fly-through of the segmented volume corresponding to the invasion site in Figure 3D–F, revealing STm as single bacteria enclosed in individual membrane-bound compartments distributed across several infected cells. Segmentation: cyan, cell monolayer; magenta, bacteria; dark blue, mucus. Isotropic voxel size after binning: $40 \times 40 \times 40$ nm. Playback at 24 frames per second.

**Supplementary Video 2. Three-dimensional reconstruction of an *S.* Paratyphi A invasion site in a human intestinal epithelial monolayer.** Human primary intestinal epithelial cells were seeded on Transwell filter inserts, cultivated for 13 days, infected with $2×10^7$ SPA for 30 min and processed for SBF-SEM. The video shows a cross-sectional (transverse) fly-through of the segmented volume corresponding to the invasion site in Figure 3G–I, revealing multiple SPA bacteria enclosed within a single large membrane-bound compartment inside a mucin granule-containing goblet cell. Segmentation: cyan, cell monolayer; magenta, bacteria; dark blue, mucus. Isotropic voxel size after binning: 40 × 40 × 40 nm. Playback at 24 frames per second.

### Figure S1

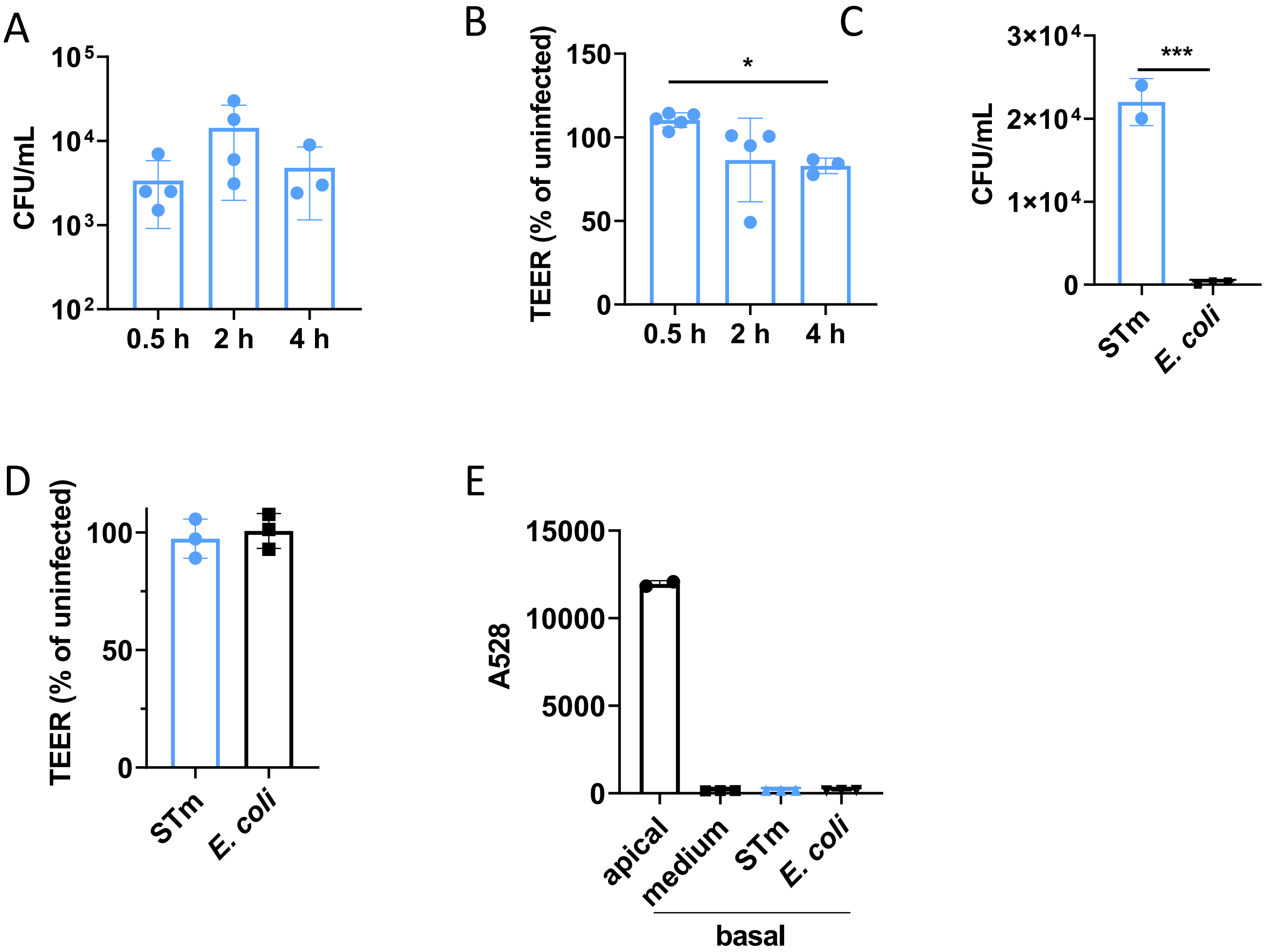

A
CFU/mL
$10^5$
$10^4$
$10^3$
$10^2$
0.5 h
2 h
4 h
B
TEER (% of uninfected)
150
100
50
0
*
0.5 h
2 h
4 h
C
CFU/mL
$3×10^4$
$2×10^4$
$1×10^4$
0
***
STm
*E. coli*
D
TEER (% of uninfected)
100
50
0
STm
*E. coli*
E
A528
15000
10000
5000
0
apical
medium
STm
*E. coli*
basal

### Figure S2

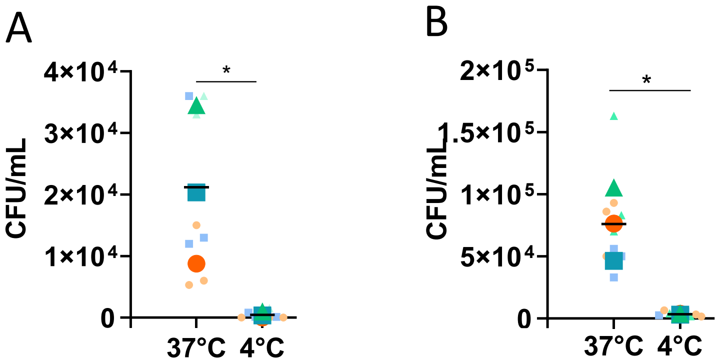

A
CFU/mL
$4×10^4$
$3×10^4$
$2×10^4$
$1×10^4$
0
*
37°C
4°C
B
CFU/mL
$2×10^5$
$1.5×10^5$
$1×10^5$
$5×10^4$
0
*
37°C
4°C

### Figure S3

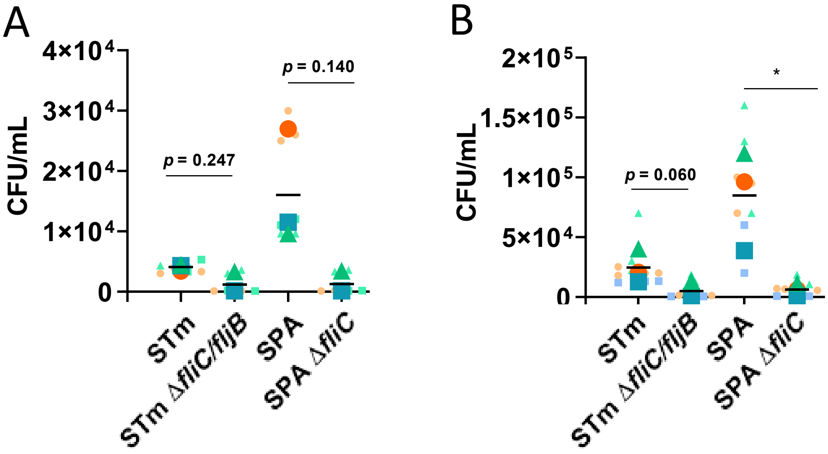


A
CFU/mL
$4×10^4$
$3×10^4$
$2×10^4$
$1×10^4$
0
$p = 0.247$
$p = 0.140$
STm
STm Δ*fliC/fljB*
SPA
SPA Δ*fliC*
B
CFU/mL
$2×10^5$
$1.5×10^5$
$1×10^5$
$5×10^4$
0
$p = 0.060$
*
STm
STm Δ*fliC/fljB*
SPA
SPA Δ*fliC*

### Figure S4

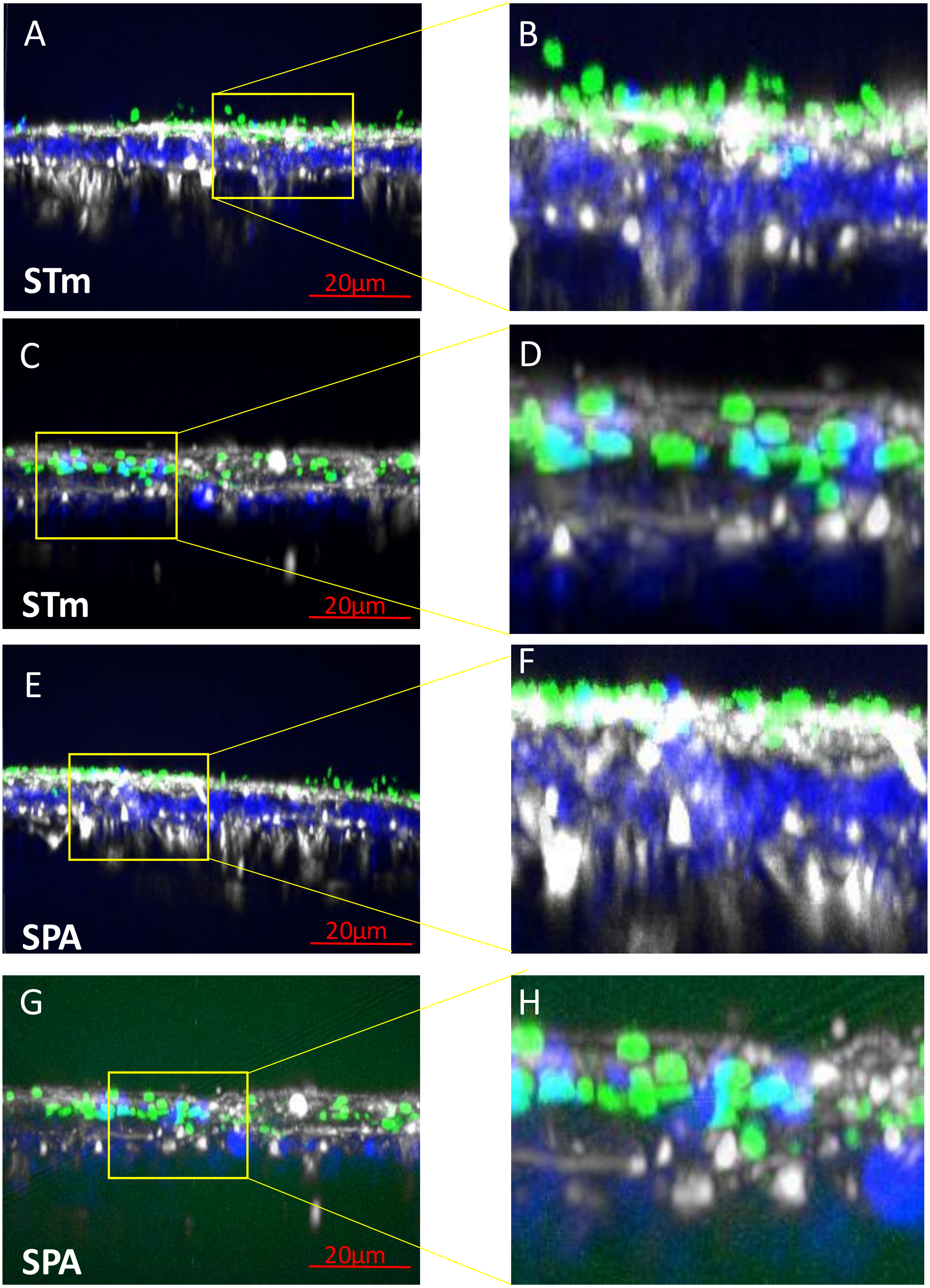



**STm/SPA** **DNA** **Actin**
